# Proteomic Markers of Nirmatrelvir–Ritonavir Response and Severe COVID-19 Progression

**DOI:** 10.64898/2026.12.14.773924

**Authors:** Mary Lynn Baniecki, Pierre M Jean-Beltran, Katherine Alex Knutson, Zhenyu Wang, Li Xi, Rhonda Cardin, Shunjie Guan, Jennifer Hammond, Edward Weinstein, Holly Soares, Craig Hyde

## Abstract

Limited understanding of how SARS CoV-2 viral replication affects host inflammation has hindered the development of molecular markers linking antiviral activity to clinical outcomes. The EPIC trials evaluated nirmatrelvir-ritonavir (NMV-r) in immunologically naïve (EPIC-HR, n=1092) and vaccine-primed (EPIC-SR, n=307) high-risk adults (e.g., age ≥ 60 years, BMI ≥ 35, diabetes, or cardiovascular disease), providing a unique opportunity to assess the host inflammatory response to infection. We examined 1,450 proteins and clinical laboratory measures longitudinally to assess molecular changes associated with NMV-r mediated viral clearance in relation to clinical outcomes (COVID-19-related hospitalization, death, and symptom resolution) across the two Phase 3 EPIC trials. NMV-mediated viral clearance was associated with reductions in interferon signaling and inflammatory cascades, especially in immunologically naïve participants. Proteomic changes, including complement activation, endothelial dysfunction, and immune exhaustion, aligned with reductions in published COVID-19 signatures. Cross-endpoint analysis identified proteins linked to treatment response, disease progression, and symptom resolution, suggesting potential biomarkers of antiviral activity for use in future clinical studies.

## Introduction

Efforts to delineate the biological systems that drive COVID-19 pathogenesis remain central to advancing biomarker-guided therapeutic development. Continued circulation of SARS-CoV-2, its disproportionate impact on high-risk and immunocompromised groups, and the substantial burden of long COVID or post-acute sequelae of infection (PASC) ─ reported in 10-30% of cases (4,5,6,7) ─ underscore the need for deeper molecular resolution. As population immunity changes and viruses evolve, accurate understanding of host responses is essential for informed clinical decisions and antiviral assessment (8, 9, 10). Biomarker-based analysis provides a framework to quantify treatment effects, stratify patients, and accelerate the development of targeted interventions (10,18). There are currently no validated proteomic biomarkers to assess antiviral treatment response, and the molecular impact of viral clearance on host inflammation has not been thoroughly studied in randomized controlled trials.

Current evidence indicates that pathogenesis involves dysregulated immune responses, impaired type I interferon signaling and persistent elevation of pro-inflammatory cytokines including IL-6, IL-1β, and TNF-α (9,10,11,12,13,18). Longitudinal proteomic analyses have further demonstrated that poor survival correlates with elevated IL-6, IL-8, IL-10, CXCL-10, CCL-2, CCL-7, and CCL-8, together with markers of tissue injury and complement activation (20,21,22,23,24,25). These maladaptive trajectories promote endothelial injury, neutrophil extracellular trap formation, and immunothrombosis (26,27). Host factors ─including advanced age (>60 years), obesity (BMI>35), diabetes, and cardiovascular disease ─ exacerbate these processes by contributing to baseline inflammation and immunosenescence (4,7). While these findings are important, few studies examine how antiviral therapies impact the host response as measured by the circulating proteome or determine if early treatment lowers persistent inflammation. Filling this gap could enhance our understanding of host pathogenesis and benefit patient care, drug discovery, and antiviral development.

Persistent immune activation and immune exhaustion are increasingly recognized as features of PASC pathogenesis. Aid and colleagues reported sustained upregulation of proinflammatory pathways, including IL-6, JAK-STAT signaling, complement activity, immune exhaustion, and metabolic dysregulation, persisting for more than 180 days after infection, supporting a model of prolonged maladaptive host responses in PASC (38). These findings raise the possibility that early antiviral therapy could interrupt upstream drivers of these programs. Consistent with this prevention hypothesis, systems immunology data from a randomized trial in established Long COVID showed only transient proteomic changes and no durable clinical benefit after a 15-day course of nirmatrelvir-ritonavir, suggesting that timing may be critical; although preliminary (Maestri E et al., preprint), these results support prospective studies with extended follow-up to test whether early attenuation of proteomic inflammation through antiviral treatment reduces PASC incidence. Early viral clearance may disrupt the inflammatory cascades that underlie PASC before they become self-sustaining, but this prevention hypothesis requires direct evaluation in prospective studies with longer follow-up.

Within this context, nirmatrelvir-ritonavir (NMV-r), the first oral protease inhibitor approved for COVID-19 treatment (14), provides an opportunity to examine whether early clearance of the virus can decrease inflammatory signaling and prevent ongoing immune activation. NMV-r combines nirmatrelvir, a potent inhibitor of the SARS-CoV-2 main protease (M^pro^) essential for viral replication, with low-dose ritonavir to enhance pharmacokinetics (15). Clinical results from the phase 3 EPIC-HR and EPIC-SR trials have been previously reported (5,14,28). In the EPIC-HR, NMV-r significantly reduced the risk of hospitalization or death by Day 28 among unvaccinated high-risk adults; in the vaccinated high-risk subgroup of the EPIC-SR clinical trial, a similar directional benefit was observed. Real-world studies have confirmed clinical benefit across diverse populations, though effect sizes vary with baseline immunity and timing of treatment (16,17). Yet, the downstream proteomic and immunological impacts of NMV-r mediated viral clearance, and the relationship to long-term outcomes, remain uncharacterized.

In this study, we performed longitudinal proteomic profiling on two distinct cohorts: unvaccinated high-risk adults from EPIC-HR (14) (NCT04960202) and vaccinated high-risk adults from EPIC-SR (28) (NCT05011513). The study examined more than 1,450 serum proteins alongside clinical evaluations of hospitalization or death, and symptom resolution. In this dual setting of natural infection and widespread vaccination, these trials offered a rare opportunity to assess antiviral effects on immunologically naïve versus memory-primed responses, providing the first dataset to directly evaluate how NMV-r modulates host viral dynamics across distinct immune backgrounds. This design allows direct assessment of which inflammatory pathways decrease after NMV-r-induced viral clearance versus those resolved by pre-existing adaptive immunity, aiding in the identification of biomarker panels for antiviral trials and patient monitoring tools that connect treatment effects to clinical outcomes.

## Results

### Study design, proteomic profiling and clinical assessments

We performed longitudinal proteomic profiling on participants from two Phase 3 EPIC trials (Fig. 1a). The primary cohorts were (1) unvaccinated, high-risk adults from EPIC-HR (14) and (2) vaccinated, high-risk adults from EPIC-SR, a standard-risk trial that enrolled a high-risk vaccinated sub-cohort (28). Following proteomic data quality assessment as described in the Methods, proteomic data were available for 1,092 participants in EPIC-HR (544 NMV-r; 548 placebo) and 307 participants in EPIC-SR (150 NMV-r; 157 placebo). For the broader clinical analysis, clinical laboratory data were available for 1,910 EPIC-HR participants (942 NMV-r; 968 placebo) and 602 EPIC-SR participants (302 NMV-r; 300 placebo). Sampling and assessment timelines are shown in Fig. 1b; the primary endpoints were Day 28 COVID-19–related hospitalization or all-cause death (EPIC-HR) and time to sustained symptom alleviation (EPIC-SR). Participant demographics are summarized in Supplementary Table 1. Unless otherwise indicated, statistical significance was defined as FDR < 0.05, as described in the Methods.

**Figure 1.**
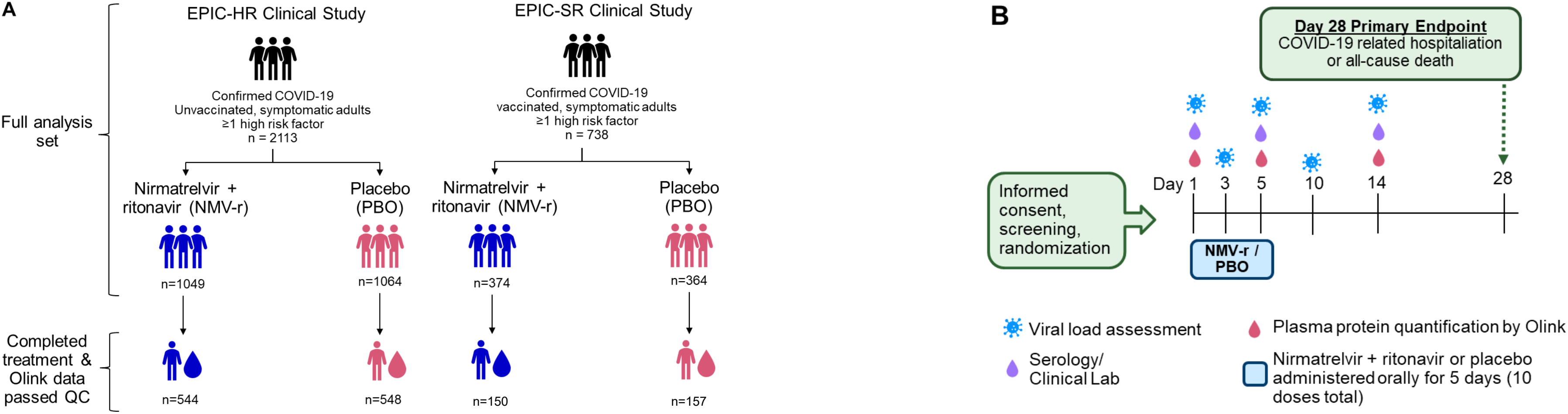
Study design and sampling schedule. **a-d,** Trial Schemas. EPIC-HR randomization high-risk adults (NMV-r, n-1,049; placebo, n=1,044); after OLINK quality control (QC), n=544 (NMV-r) and n=548 (placebo) were analyzed. EPIC-SR analysis included cohort of randomized vaccinated high-risk adults (NMV-r, n=374; placebo, n=364) all passed QC. **b,** Sampling timeline, NMV-r, or placebo was administered on Days 1-5 (10 doses). Plasma for proteomics, serology, and clinical laboratory assessments were collected at baseline, Day 5, and Day 14. Viral load was assessed on Days, 1, 3, 5,10 and 14. The primary endpoint (hospitalization or death) was evaluated at Day 28.

### NMV-r induces rapid attenuation of inflammatory proteins

NMV-r treatment was associated with early, coordinated decreases in interferon-responsive and chemokine proteins. Although many proteins exhibited significant Day-14 changes from baseline (CFB) in both arms, reductions in interferon-related markers and chemokines were more pronounced in NMV-r recipients on Day-5. (Fig. 2a–d), indicating that viral load reduction by NMV-r accelerates resolution of the host interferon and chemokine response. Within the NMV-r arms, Day-5 CFB magnitudes were broadly similar across EPIC-HR (unvaccinated) and EPIC-SR (vaccinated). However, the placebo arm in EPIC-SR generally showed larger Day-5 CFBs than the EPIC-HR placebo arm (Fig. 2 a-b vertical axes, and Extended Data Table 1 and 2). Consequently, the placebo-adjusted Day-5 treatment effect (NMV-r vs placebo) was larger in EPIC-HR, yielding more proteins meeting FDR < 0.05 in EPIC-HR than in EPIC-SR (Fig. 2 e-f). This difference may be partly attributable to the larger EPIC-HR sample size and baseline immune priming in the vaccinated cohort.

**Figure 2.**
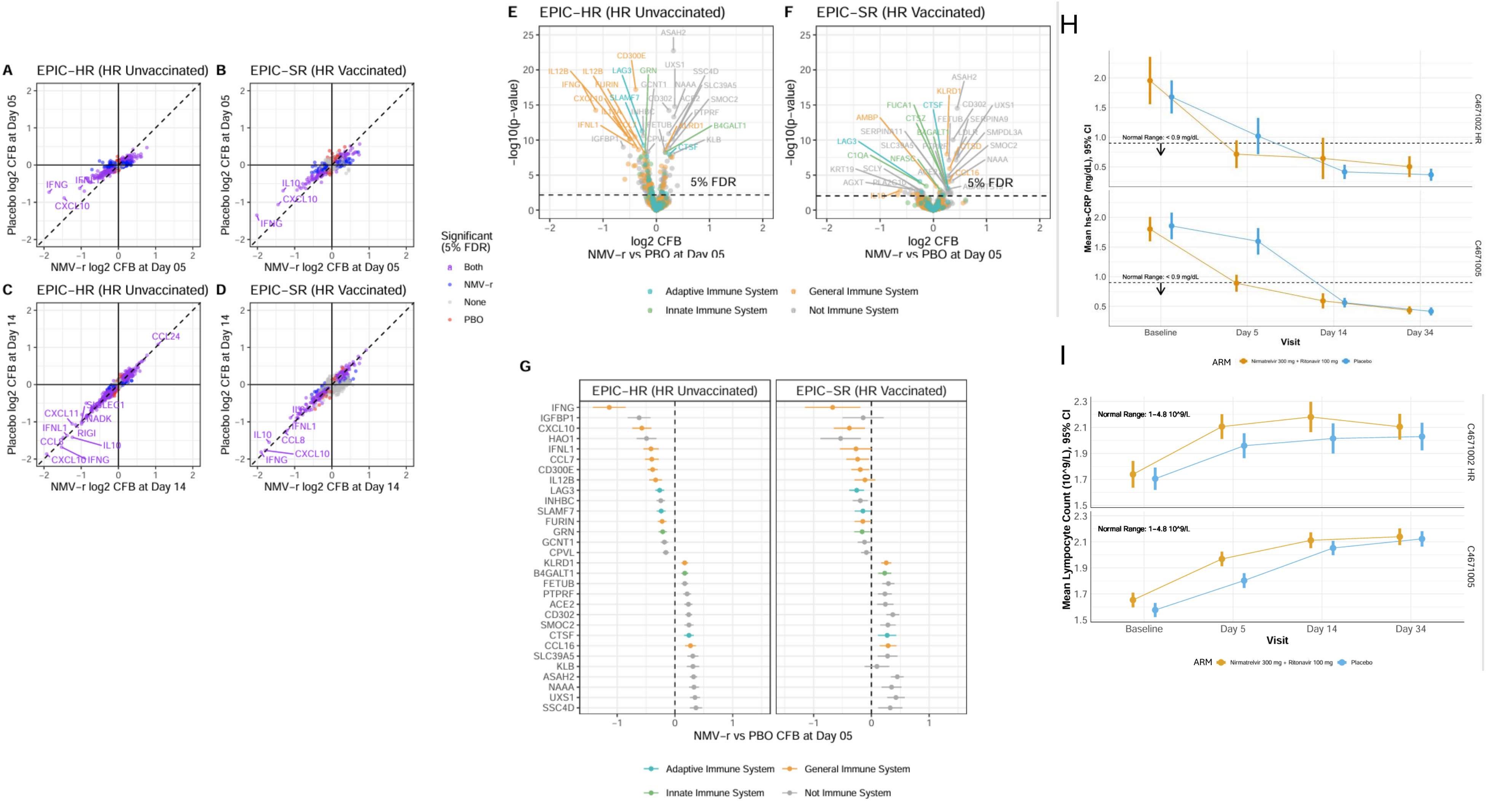
NMV-r treatment rapidly attenuates interferon-driven inflammation. **a-d.** Mean change from baseline (CFB; log2 scale) with 95% confidence intervals (CI) for pathway-grouped proteins. **a, b,** Day 5 NMV-r versus placebo CFB for EPIC-HR (unvaccinated) and EPIC-SR (vaccinated). **c, d**, Corresponding Day 14 CFB. **e, f** Day 5 volcano plots (NMV-r versus placebo CFB) defining treatment-responsive proteins; points and labels colored by immune function (adaptive, innate, general, non-immune). Proteins labeled by name satisfy FDR < 0.05 for both e and f and were additionally restricted to the 30 most significant proteins for figure e. **g**, Forest plot of top 30 (by p-value, all with FDR < 0.05) Day 5 treatment-responsive proteins ranked by effect size; **h, I** Representative clinical laboratory trajectories (mean CFB ± 95% CI) for hs-CRP and lymphocyte count. NMV-r (orange) and placebo (blue) are shown throughout. Linear mixed models with Benjamini-Hochberg correction (FDR <0.05); full statistics in Supplementary Table 2-3; Extended Data Table 1-4.

Day-5 treatment-response proteins were predominantly immune-related, consistent with accelerated resolution of infection-associated inflammation. In EPIC-HR, NMV-r-treated participants showed significantly greater Day-5 reductions (FDR < 0.05) than placebo in interferon markers (IFNу and IFNλ-1) and chemokines (CXCL-10) (Fig. 2 a, e). EPIC-SR showed concordant but attenuated placebo-adjusted Day-5 reductions relative to EPIC-HR, with the difference in NMV-r treatment compared to placebo often achieving only nominal significance (p < 0.05) (Fig. 2 b, f, g). By Day-14, both NMV-r and placebo showed similar changes from baseline in both trials, consistent with disease resolution in both arms at this later time point (Fig. 2c, d). Full lists of significant proteins and summary statistics are provided in Supplementary Table 2; Extended Data Table 1 and 2.

To characterize how baseline immunity shaped treatment response, we compared placebo-adjusted Day-5 changes from baseline following NMV-r treatment and identified differences in the magnitude of shared host-response patterns (Fig. 2e–f). Noteworthy proteins in the vaccinated EPIC-SR cohort included markers associated with metabolic regulation, tissue remodeling, and proteolysis, including C1QA and CTSD (FDR < 0.05). These proteins were also significant in the unvaccinated EPIC-HR cohort which additionally showed significant changes in innate immune mediators (IFNу and CD300E), chemokines (CCL-7 and CXCL-10), and proteases (FURIN and GCNT-1). Proteins that showed strong associations played roles in host-response mechanisms, including viral entry (ACE-2), metabolic regulation (FETUB), and glycosylation (B4GALT-1, ASAH-2). The strongest signals seen in EPIC-HR also appeared in EPIC-SR, though their effect sizes were smaller (see Fig. 2g). Supplementary Table 2 and Extended Data Tables 1 and 2 contain lists of key proteins and summary statistics.

### NMV-r–Associated Changes in Clinical Laboratory Parameters

To assess clinical concordance, we evaluated NMV-r-associated changes in routine laboratory markers. In line with the proteomic results, NMV-r treatment was associated with decreases in inflammatory markers in both cohorts. The largest placebo-adjusted Day-5 change was observed for high-sensitivity C-reactive protein (hs-CRP), especially in EPIC-HR (Fig.2h; Supplementary Fig.2). In the NMV-r arm, hs-CRP declined to within the normal range by Day-5 in both cohorts (normal defined as <0.9mg/dL; EPIC-HR Day-5 mean hs-CRP: 0.89 [0.747, 1.03], EPIC-SR Day-5 mean hs-CRP: 0.715 [0.481, 0.948]).

This decline was significantly greater than placebo in EPIC-HR but not in EPIC-SR, where the placebo arm showed a comparable reduction (Day 5 placebo-adjusted nominal pvalues: p_EPIC-HR_ = 3.79e-11, p_EPIC-SR_ = 0.143). hs-CRP remained within the normal range through Day-14 and Day-34 in both treatment arms (Fig. 2h). Lymphocyte counts recovered earlier in NMV-r treated participants in EPIC-HR (Day 5 vs. placebo; p=0.0073) but not in EPIC-SR (p = 0.829), with greater magnitude of recovery observed in EPIC-HR (Fig. 2i). Mean levels of acute-phase reactants (ferritin, haptoglobin, LDH, fibrinogen) declined progressively after Day 5 across study visits with and without NMV-r treatment (Supplementary Fig. 2; Extended Data Table 3, 9, 10).

### Proteomic signatures predict disease progression

We evaluated associations between protein abundances and prospective severe disease progression defined as COVID-19-related hospitalization or all-cause death (HSPD) in EPIC-HR and compared these with analyses of prospective symptom resolution (Fig 3a, b). Due to the low number of severe events in the NMV-r group, severe progression analysis was restricted to the EPIC-HR placebo arm; EPIC-SR had too few progressors in both arms for meaningful statistical analysis. Analyses in the EPIC-HR placebo group therefore characterize natural disease progression in the absence of antiviral treatment or vaccination.

**Figure 3.**
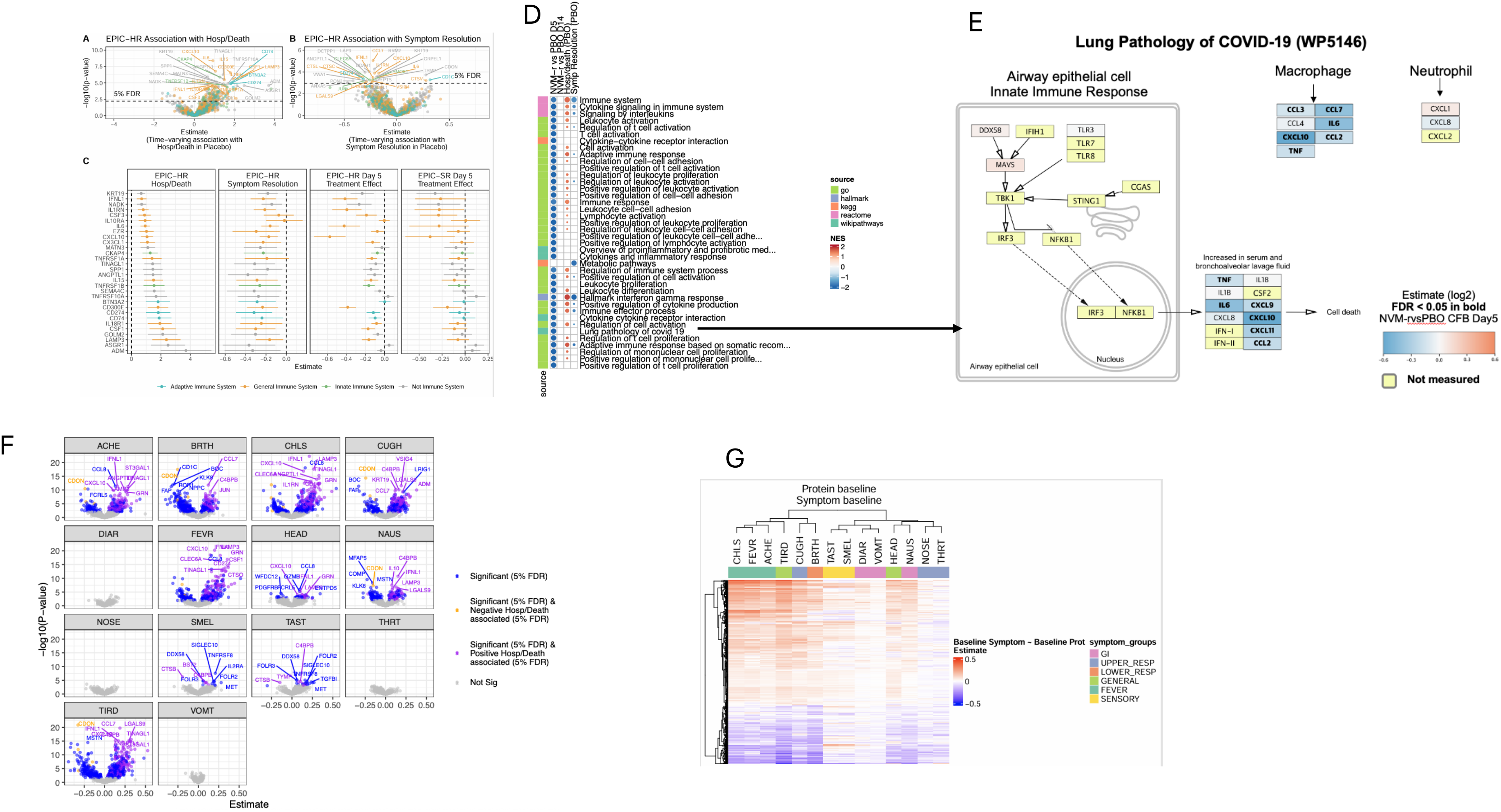
Proteomic signatures of disease progression and symptom burden. **a-b,** Volcano plot of time-varying protein associations with incident hospitalization or death (HSPD) (**a**) or symptom resolution (**b**). Points and labels colored by immune function (adaptive, innate, general, non-immune). Proteins labeled by name satisfy FDR < 0.05 for both e and f and were additionally restricted to the 30 most significant (by p-value) proteins for figure. **c,** Forest plot of top 30 proteins associated with HSPD ranked by effect size and their corresponding effect size and 95% CI across HSPD, symptom, resolution, and day 5 treatment effect in EPIC-SR and EPIC-HR studies. **d,** Bubble plot showing pathway enrichment results (gsea) from summary statistics from NMV-r treatment effects, association with HSPD, and association with symptom resolution in EPIC-HR. Color indicates normalized enrichment scores (NES) and size indicates significance, with larger dots having smaller p values. The 40 pathways with the most significant p-values across all categories are shown, and only dots for enrichments with FDR < 0.05 are displayed. **e** Graphical representation of the Lung Pathology of COVID-19 pathway (WP5146) from Wikipathways (53). NMV-r treatment effects in EPIC-HR are overlaid into protein nodes. Proteins in the pathway that were not measured are shown in yellow. **f**, Volcano plots showing protein and symptom association at baseline in EPIC-HR. Points are colored for significant association between symptoms and proteins, as well as their significant association with hospitalization or death. A subset of significant proteins are highlighted. The facets show symptom abbreviations. **g**, Symptom-associated heatmap at baseline; proteins with dual progression associations highlighted. All p-values adjusted by Benjamini-Hochberg (FDR < 0.05). Symptom abbreviations: ACHE for Muscle or Body Aches, BRTH for Shortness of Breath, CHLS for Chills, CUGH for Cough, DIAR for Diarrhea, FEVR for Feeling hot or feverish, HEAD for Headache, NAUS for Nausea, NOSE for Stuffy or Runny Nose, SMEL for Sense of Smell, TAST for Sense of Taste, THRT for Sore Throat, TIRD for Low Energy or Tiredness, VOMT for Vomit. Full statistics in Supplementary Table 3-4; Extended Data Tables 4, 7, 9, 10, 10, 13,15,16,17,18).

The strongest prospective predictors of hospitalization or death in the EPIC-HR placebo arm included markers of endothelial dysfunction (ADM), complement activation (C1QA), tissue injury (SPP-1, KRT-19), inflammatory mediators (LAMP-3, GRN), interferon-responsive cytokines (IL-6, IFNλ-1), chemokines (CXCL-10, CX3CL1), immune checkpoint proteins (CD300E, TNFRSF1A) and metabolic regulators (NADK, ANGPTL-1). Full statistics are provided in Supplementary Table 3 and Extended Data Tables 7, 13, 15, and 16 for full statistics. In the EPIC-HR placebo arm, top prospective associations with symptom resolution included chemokines (CCL-7, CXCL-10), interferon-responsive cytokines (IFNλ-1 and IL-6), inflammatory regulators (IL-1RN, DDAH-1), tissue injury markers (KRT-19), and lysosomal proteins (CTSL, RRM-2). Full statistics are provided in Supplementary Table 3 and Extended Data Table 7 for full statistics.

For systematic cross-endpoint comparisons, we defined a reference set of the top 30 proteins (by p-value; all FDR < 0.05) prospectively associated with COVID-19-related hospitalization or all-cause death in the EPIC-HR placebo arm (the severe progression (HSPD) set; Fig. 3c). Although direction was not a selection criterion, all 30 proteins were associated in the same direction, with higher levels linked to incident HSPD. Key proteins included interferon-stimulated proteins (CXCL-10, IFNλ-1), tissue injury markers (KRT-19, SPP-1), immune mediators (LAMP-3, CD300E), and cytokine receptors (TNFRSF1A). Higher levels of these proteins were linked to slower symptom resolution and, with few exceptions, showed significant Day-5 reductions in NMV-r-treated participants versus placebo in EPIC-HR, with similar but less pronounced effects in EPIC-SR (Fig. 3c).

### Pathway-level enrichment

We evaluated pathway-level enrichment to contextualize protein associations, focusing on placebo-adjusted Day-5 changes from baseline with NMV-r treatment in EPIC-HR (Fig. 3d). Gene set enrichment analysis indicated that pathways associated with cytokine signaling, cell activation, immune effector functions, and viral response demonstrated negative enrichment for placebo-adjusted Day-5 CFB in NMV-r treated participants. This finding aligns with prior observations of accelerated resolution of infection-related inflammation. For example, the lung pathology of COVID-19 pathway (WikiPathways (53) WP5146 [PMID 33132005]) was among those negatively enriched (Fig 3d), and examination of individual proteins within this pathway showed that many cytokines secreted by airway epithelial cells and immune cells including CXCL-10, IL-6, CCL-7, CCL-3, CCL-2, TNF, and INF-I/II, declined in NMV-r-treated participants relative to placebo at Day 5. (Fig 3e).

Proteins associated with severe progression (HSPD) showed enrichment for interferon signaling, cytokine and chemokine production, myeloid activation, complement, coagulation, and acute-phase pathways. A strong innate immune signal comprising interferon-stimulated genes (CXCL-10, IFNλ-1, CXCL-11), pro-inflammatory cytokines (IL-6, TNF superfamily members), and complement factors (C1QA) ─ was positively associated with incident HSPD and negatively associated with symptom resolution. Several adaptive immune pathways were positively associated with incident HSPD while also being negatively associated with both symptom resolution and Day-5 placebo-adjusted CFB in NMV-r-treated participants ─ these included lymphocyte-mediated immunity, αβ T cell activation, and somatic recombination (Fig. 3d). Elevated cytokine, TNFα/NF-κB, chemokine, and inflammatory pathway activity was positively associated with incident HSPD and negatively associated with symptom resolution; several of these pathways, including TNFα signaling and cytokine-receptor interaction, also showed negative enrichment in NMV-r-treated participants at Day-5 (Fig. 3d).

### Baseline proteomic correlates of symptom burden

To characterize the influence of early infection biology on baseline clinical presentation, we analyzed the relationship between baseline proteomic abundances and specific symptom domains in EPIC-HR participants (Fig. 3f, g). Protein associations were heterogeneous across symptom domains, with systemic inflammatory symptoms showing the strongest correlations. Chills showed the most significant associations, including interferon-stimulated proteins (IFNλ-1, CXCL-10), chemokines (CCL-7), and inflammatory mediators (LAMP-3, TINAGL-1, GRN). Fever associations similarly included CXCL-10, CCL-8, CXCL-11 and CLEC6A. Fatigue and body aches showed overlap with these systemic markers, reflecting shared innate immune biology. Notably, a subset of symptom-associated proteins overlapped with those independently and positively associated with HSPD (Fig 3f), linking baseline symptom burden with disease progression risk. These proteins were primarily detected in participants with chills, fever, cough, and fatigue.

Fewer associations were observed for gastrointestinal symptoms, nasal congestion, and chemosensory dysfunction, likely due to limited statistical power from narrower symptom scores. Anosmia and ageusia were associated with lysosomal and folate receptor proteins (CTSB, CTSS, FOLR1, FOLR2). Respiratory symptoms including breathlessness and cough were linked to myeloid-associated proteins (CCL-7, CDON, BOC, CD1C, ADM, LRIG1). Nausea associations included MFAP5 and LGALS9, and headache was associated with growth factor signaling proteins (PDGFR-related, KLK8) (Fig. 3f). Full lists of proteins, pathways and summary statistics are provided in Extended Data Tables 13,15 and16.

Hierarchical clustering of baseline proteomic profiles revealed distinct patterns across symptom domains (Fig. 3g). Fever and chills clustered together, consistent with their shared interferon and inflammatory protein associations. Proteomic profiles for systemic symptoms (fatigue, body aches) clustered with those of lower respiratory symptoms (cough, dyspnea). Sensory, gastrointestinal, upper respiratory, and headache symptoms formed distinct clusters with fewer significant protein associations than systemic or respiratory symptoms.

### NMV-r treatment reproduces and alters previously reported proteomic signatures

To validate our findings, we evaluated three published COVID-19 protein signatures using the EPIC-HR dataset: the Suhre *et al.,* aggregated COVID-19 signature, the Filbin *et al.,* severe disease signature, and the Talla *et al.,* PASC signature (references 11-13; Supplementary Table 5 and 6). Rank-based, sample-level enrichment scores (ssGSEA, PMID 30563849) were computed for each participant and tested across study contrasts. All three signatures reproduced their defining disease associations.

Each signature declined in NMV-r treated participants relative to placebo by Day-5 and was positively associated with progression to HSPD in EPIC-HR (Fig. 4a). The Suhre aggregated COVID-19 signature showed the strongest association with HSPD and NMV-r treatment response, followed by the Filbin severe disease and Talla PASC signatures. The Talla PASC signature exhibited broader confidence intervals than the Filbin set, consistent with its smaller gene count. Supplementary Tables 5 and 6 include enrichment statistics and overlap counts.

**Figure 4.**
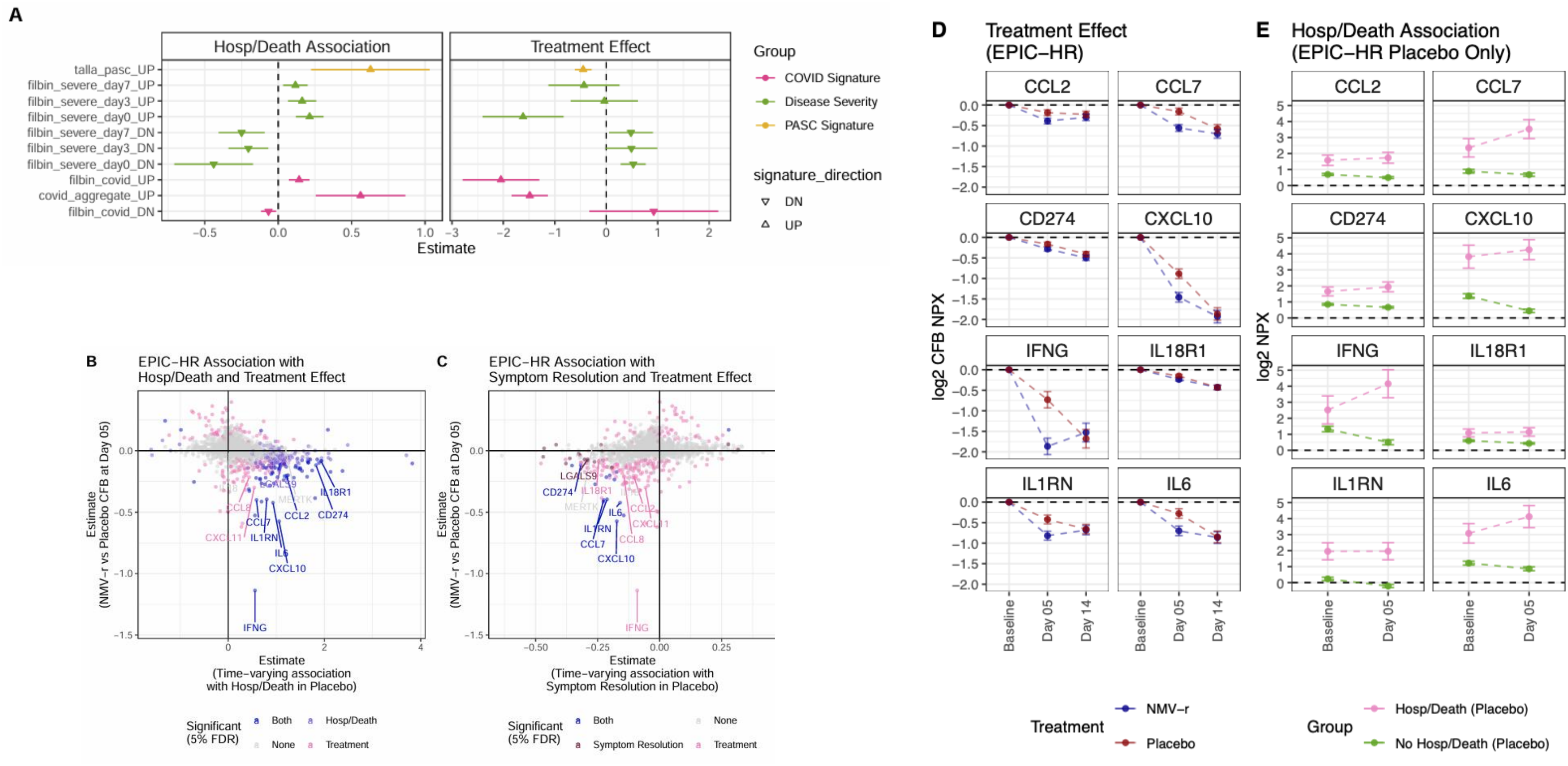
Translational biomarker panel linking prognosis to treatment response. **a.** Forest plots showing time-varying associations with HSPD and Day 5 treatment effects using normalized enrichment scores (NES) calculated from sample-level proteomics data and published COVID-19 severity signatures (Filbin, Suhre, Talla) using ssGSEA (61, 62). Shown are estimates and 95% CI. **b**, Scatter plot comparing protein association with HSPD (x-axis) and Day 5 NMV-r treatment effect (y-axis); points and labels colored by significance in one or both tests. **c**, Scatter plot comparing prospective protein association with symptom resolution (x-axis) and Day 5 NMV-r treatment effect (y-axis); points and labels colored by significance in one or both tests. Proteins that are part of the Suhre *et al.,* aggregated COVID-19 signature are labeled in both **b** and **c**. **d.** Log2 change from baseline estimates by treatment arm for the 8 proteins that are part of the Suhre et al., aggregated COVID-19 signature and have both significant treatment effect (Day 5 EPIC-HR) and association with HSPD. Bars indicate 95% CI. **d** Log2 NPX estimates for the same 8 proteins as panel **c** stratified by eventual Hospitalization/Death (HSPD), with values from samples collected after HSPD censored out. Bars indicate 95% CI. Supplementary Table 4.

We compared the content of published proteomic sets using an UpSet plot (Supplementary Fig. 2a, b), which illustrated substantial overlap among them, potentially contributing to their concordant results across study contrasts. A targeted comparison of the Talla PASC set and the Filbin severe disease set showed that the Filbin UP set (n=815) subsumed the smaller Talla PASC set, with exclusive intersection sizes of 44, 7, 2, and 2 proteins, respectively. In contrast, the coagulation pathway (GO:0007596) showed minimal overlap with the Suhre and Filbin signatures and limited enrichment in progression or treatment contrasts (Supplementary Table 6). Supplementary Tables 5 and 6 contain the complete enrichment statistics and overlap counts.

### Proteins jointly associated with disease progression and treatment response

To identify proteins relevant to both disease severity and treatment response in EPIC-HR, we plotted each protein’s association with HSPD against its placebo-adjusted Day-5 NMV-r treatment effect (Fig. 4b), and separately against its association with symptom resolution (Fig. 4c). Proteins with an FDR <0.05 in both directions were considered dual-significant, and were prioritized as candidates linking antiviral efficacy with relevant disease biology.

Proteins significant for treatment effect that were also significantly associated with HSPD (Fig. 4b, 4c) included several found in the Suhre et al., aggregated COVID signature: IFNγ, CCL-2, CXCL-10, IL-6, CCL-7, IL-1RN, CD274 (PDL-1), and IL18R1. Notably, INFу showed the largest treatment effect magnitude out of all proteins measured. Additionally, several of these proteins are also associated with symptom resolution including IL-6, CD274, IL-1RN, CCL-7 and CXCL-10. These were positively associated with HSPD, negatively associated with symptom resolution, and significantly reduced by NMV-r treatment at Day-5. Longitudinal estimates of selected significant proteins and their association with treatment effect and HSPD are shown in figure 4d, illustrating the magnitude and consistency of NMV-r treatment effects relative to placebo across study visits.

## Discussion

Viral replication is the primary driver of the systemic inflammatory response in acute COVID-19, and early clearance by NMV-r leads to coordinated attenuation of interferon-stimulated and inflammatory pathways. These proteomic changes are consistent with removal of the viral stimulus rather than direct immunomodulatory activity of the drug. By combining longitudinal proteomic profiling of more than 1,450 proteins with clinical outcomes, we identified proteins associated with severe progression, treatment response, baseline risk, and recovery biology.

Three factors affected the proteomic response to NMV-r mediated viral clearance: viral load, baseline inflammatory tone, and serologic background. These factors shaped the degree to which interferon and chemokine driven innate responses could be attenuated once viral replication was suppressed (9,10,18). In EPIC-HR, ongoing viral replication in immunologically naïve individuals sustained a broad innate immune response; early viral clearance by NMV-r accelerated the decline of interferon- and chemokine-driven pathways leading to rapid reductions in IFNγ, CXCL-10, IL-6, TNF, and CD300E relative to placebo. Notably, IFNγ showed the largest treatment-effect magnitude among proteins measured and was also positively associated with severe disease progression, linking its treatment response to clinically relevant disease biology. In vaccine-primed participants (EPIC-SR), pre-existing adaptive immunity accelerated viral clearance and narrowed the window in which antiviral therapy could influence trajectories, leaving only the most conserved innate signals such as complement activation and lysosomal proteolysis detectable above placebo (29, 30). These patterns align with evidence that Th1/Th2 balance and adaptive priming shape the magnitude and duration of innate responses (18). Concordance between proteomic trajectories and conventional inflammatory markers, including hs-CRP, lymphocyte count, and ferritin further anchors these molecular signatures to clinically meaningful physiology and supports their potential as proxies for established clinical endpoints (26,27,31,32).

Progression to severe disease (hospitalization or death) was characterized by sustained activation of innate immune pathways, whereas early viral clearance by NMV-r was associated with attenuation of these inflammatory pathways. Elevated markers of endothelial dysfunction (ADM, FLT-1, VWF), complement activation (C1QA), tissue injury (KRT-19, SPP-1), and acute-phase response (PTX-3) were associated with severe progression and are consistent with a trajectory of uncontrolled inflammatory amplification driven by TLR/NF-κB signaling, complement activity, and neutrophil recruitment (19, 26, 27). Consistent with this biology, IL-6, TNF, IFNγ, CXCL-10, and IL1RN were elevated in participants who progressed to HSPD in our study. Persistent IL-6 and TNF-α signaling has been linked to endothelial injury, neutrophil extracellular trap (NET) formation, and immuno-thrombosis, converging on coagulopathy and, in severe cases, disseminated intravascular coagulation (DIC) and multi-organ injury (39, 42). These findings are consistent with cytokine-storm models in which NLRP3-driven pyroptosis in monocytes and macrophages amplifies inflammation (40, 41). The immune checkpoint receptor CD300E was also elevated in participants who later progressed, supporting its potential as a marker of innate immune dysregulation (20, 21). Individuals with risk factors such as obesity, diabetes, cardiometabolic comorbidities, immunocompromised status, and older age (≥65) may have greater baseline inflammatory burden, potentially, lowering the threshold at which viral replication triggers the complement- and NET-driven cascade underlying severe outcomes and post-acute sequelae (PASC) (4, 7), further supporting the rational for early antiviral treatment in patients at increased risk of severe disease

Baseline symptom-specific proteomic associations linked early clinical presentation to innate immune biology. Systemic febrile symptoms (chills, fever, and fatigue) were associated with interferon-stimulated markers and inflammatory chemokines that overlap with severe progression signatures (9, 10), including CXCL-10, IFNλ-1, LAMP-3, GRN, and CCL-8. Respiratory symptoms mapped to myeloid-associated pathways, including CDON, CD1C, BOC, and CCL-7, whereas anosmia and ageusia/dysgeusia were linked to lysosomal proteins, particularly CTSB, consistent with lysosomal involvement in olfactory epithelial biology (24, 25). Neurological symptoms such as headache were associated with CCL-2, consistent with its role in neuroimmune signaling. GRN, CDON, and CCL-7 were associated with myeloid- and neutrophil-driven networks and correlated with both acute symptom burden and risk of severe progression, connecting symptom domains to shared innate drivers (37).

Clinical laboratory markers mirrored these proteomic programs. IL-6, IFN-α, and interferon-stimulated pathways induce acute-phase proteins such as CRP, ferritin, and haptoglobin, while also promoting endothelial activation, tissue injury, and coagulation abnormalities. The observed proteomic shifts were consistent with well-established physiological relationships in the literature in which IL-6 drives hepatic production of hs-CRP; CXCL-10 elevation paralleled activation of coagulation pathways reflected in D-dimer; and tissue-injury signals such as KRT-19 tracked with LDH and haptoglobin. Improvements in hs-CRP, ferritin, and fibrinogen following NMV-r viral clearance therefore provide complementary physiological readouts of the same innate immune cascades observed at the proteomic level.

Independent evaluation of three published COVID-19 serum proteomic signatures — Suhre, Filbin and Talla—demonstrated consistent associations with severe progression and attenuation following viral clearance (11, 12, 13). Their substantial overlap may contribute to their concordant associations with severe progression. Viral clearance by NMV-r attenuated these signatures in a direction consistent with reduced inflammatory drive. Greater persistence of these of these inflammatory markers was linkedto delayed clinical recovery, reinforcing the importance of interrupting the innate cascade before it becomes self-sustaining. The convergence of independent signatures on the same treatment-responsive and progression-associated proteins underscores the biological coherence of these pathways.

NMV-r treatment-responsive markers overlapped with persistent inflammatory signatures reported in long COVID, including sustained JAK-STAT signaling, IL-6, complement activation, and T-cell exhaustion (38). Unresolved inflammatory processes that drive acute endothelial injury, NET formation, and coagulopathy may also contribute to chronic immune activation and tissue damage seen in PASC, linking acute and post-acute phases through a shared inflammatory mechanism (38, 7). The CCL-2-GRN axis may link peripheral innate signaling to neurocognitive manifestations such as brain fog (34, 35). These observations raise the hypothesis that early viral clearance may prevent inflammatory trajectories before they become self-sustaining. These observations raise the hypothesis that early viral clearance my prevent inflammatory trajectories before they become self-sustaining. Recently, findings from the PANORAMIC Norway trial suggest a potential role for NMV-r treatment during acute infection in reducing subsequent PASC risk, warranting further investigation (48). This is distinct from whether antiviral therapy benefits established PASC, for which randomized trials have not demonstrated efficacy (5). Prospective studies with extended follow-up will be required to determine whether earlier and more complete viral clearance reduces PASC risk.

From proteins consistently associated with both disease progression and treatment response, a focused marker set with near-term translational potential emerges: hs-CRP, lymphocyte count, IL-6, IFNγ, IL-10, CXCL-11, CXCL-10 (IP-10), CCL-2, CCL-7, and complement surrogates (C3/C4). IL-6 is particularly informative, as sustained elevation drives endothelial injury and immunothrombosis, and prior evidence links IL-6 levels to severe outcomes and differential benefits from IL-6 receptor blockade (43–46). CCL-2 carries additional relevance through its association with neurological symptom severity and neurocognitive symptoms of PASC (34, 35). The translational relevance of this marker set is reinforced by its convergence with commercial clinical assays. Labcorp’s *COVID-19 Severe Disease Progression Risk Profile*— which includes CRP, D-dimer, ferritin, IL-6, LDH, NT-proBNP, procalcitonin, and the neutrophil-to-lymphocyte ratio— targets the same inflammatory, coagulation, and tissue-injury pathways identified in our proteomic analyses, supporting the feasibility of incorporating these markers into antiviral trial endpoints and routine clinical risk stratification.

Strengths of this study include large, randomized cohorts with two distinct immune backgrounds, extensive proteomic profiling, and integration with clinical outcomes.

Limitations include the small number of hospitalization or death events, enrollment restriction to the Delta and early Omicron waves, reliance on self-reported symptoms, and sample collections no later than Day 14, preventing assessment of long-term outcomes such as PASC. Additionally, Olink NGS Explore proteomic data are semiquantitative and were not independently validated using immunoassays.

In summary, NMV-r mediated viral clearance attenuates interferon signaling, inflammatory cascades, and proteins associated with severe progression with the breadth and timing of effects reflecting the degree of pre-existing immunity. Independently derived COVID-19 signatures corroborated these findings and provided a biologically grounded framework for antiviral trial design and patient monitoring. Mechanistic insights into NF-κB-driven inflammatory amplification, NLRP3 inflammasome activation, NET formation and coagulopathy highlight the downstream consequences of unresolved viral replication and provide a molecular rationale for early antiviral intervention. Validation across diverse populations, viral variants, and extended follow-up periods will be essential to evaluate and standardize these markers for antiviral drug development and clinical care.

## Author Approval and bioRxiv statement

All authors have reviewed and approved this manuscript for submission. It has not been published elsewhere prior to being uploaded into bioRxiv.

---

**Supplementary Figure 1.**
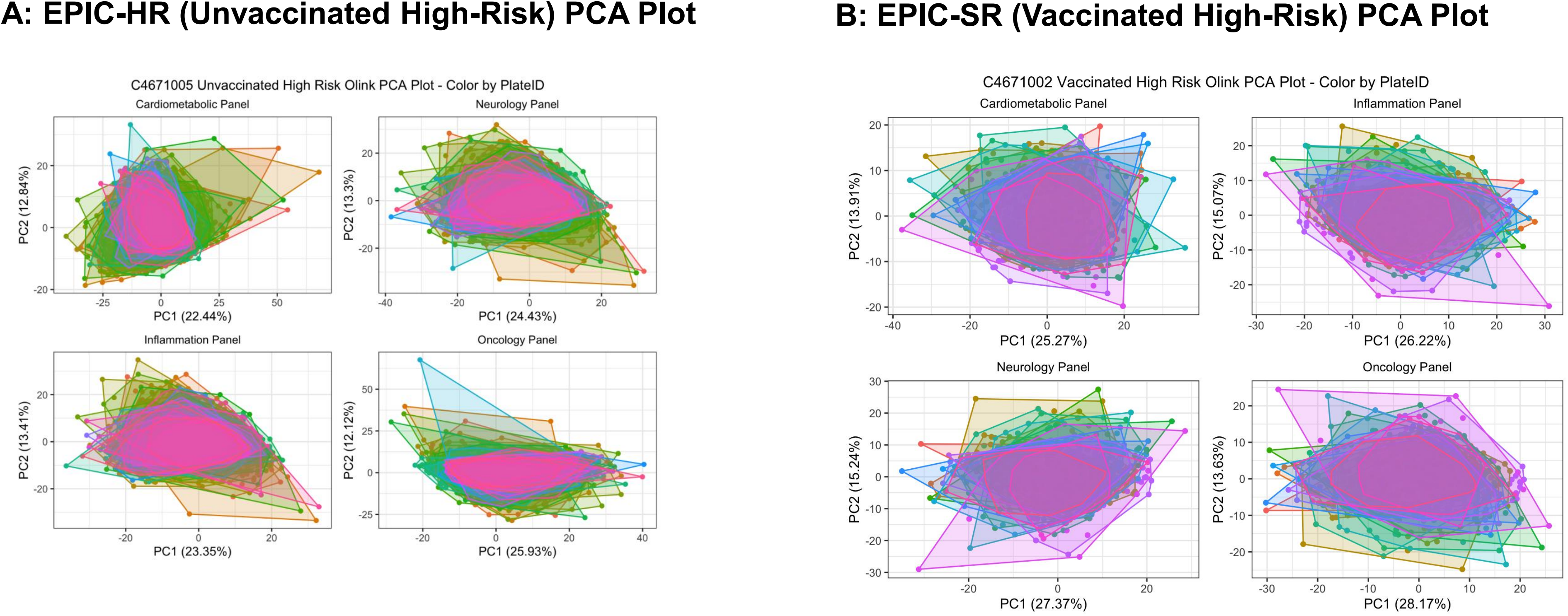
Proteomics quality control. **a,** proteomics PCA plot for EPIC-HR (unvaccinated high risk population). **b,** proteomics PCA plot for EPIC-SR (vaccinated high-risk population)

**Supplementary Figure 2.**
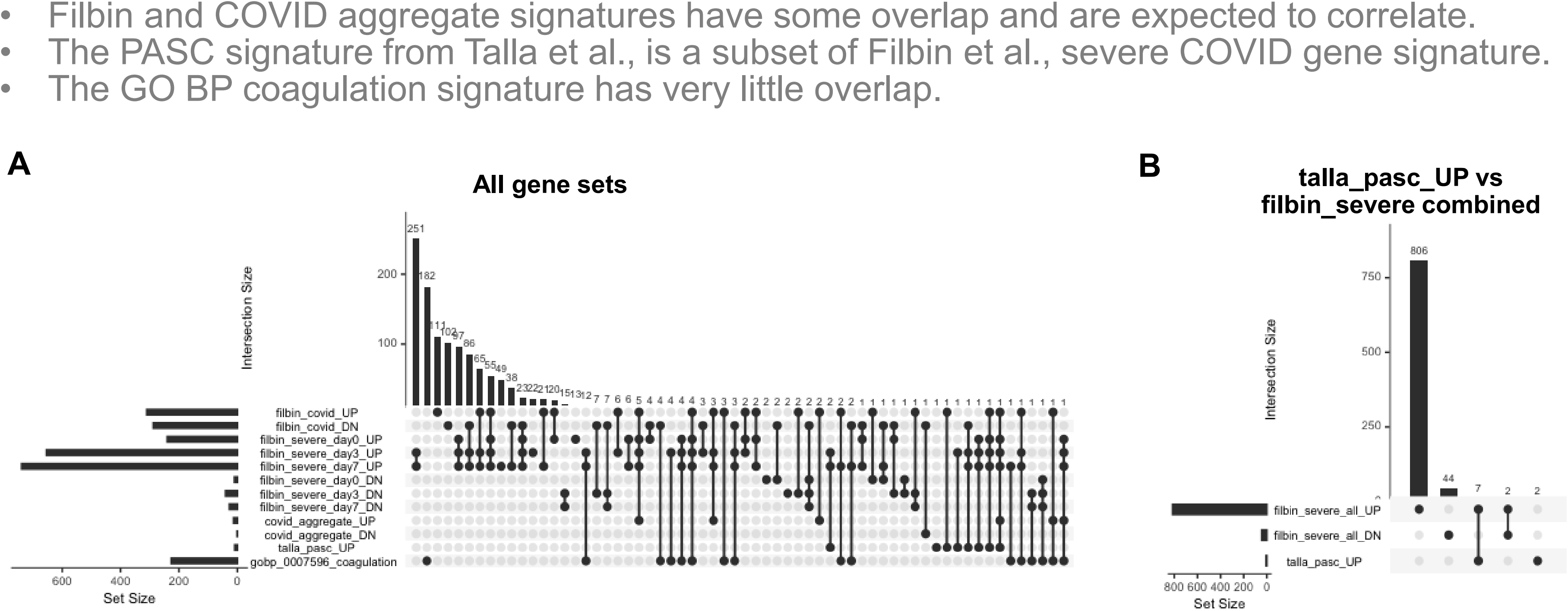
Signature intersections and correlations. **a,** UpSet plot showing set sizes and intersections for Filbin severity signatures, Suhre COVID-19 aggregate, Talla PASC, and GO:0007596 (coagulation pathway). Largest intersection labeled; membership lists in Supplementary Table 6. **b,** Left: pairwise correlation matrix of signature membership. Right: focused UpSet comparing Talla PASC with Filbin severe (n=806); GO:0007596 shows minimal overlap. Raw intersection counts shown; enrichment statistics calculated using rank-based methods.

**Supplementary Figure 3.**
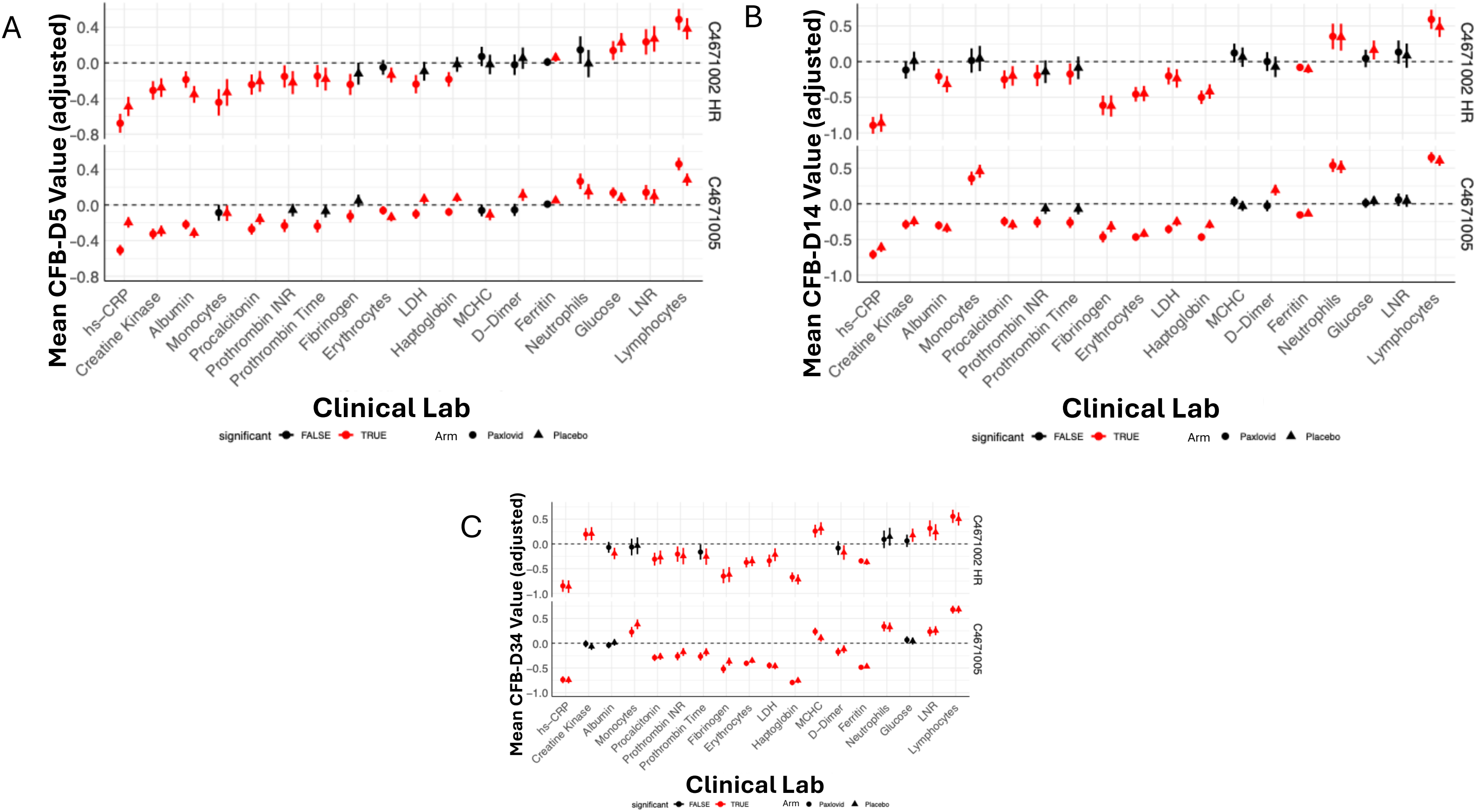
Longitudinal clinical laboratory responses by treatment. Forest plots of least-squares mean estimates from linear mixed-effects models of normalized change-from-baseline in 15 selected clinical laboratory measures. Models included fixed effects for visit, treatment arm, and interaction, with a random subject effect. For each plot, the upper facet shows results for EPIC-SR (vaccinated), and the lower facet shows results for EPIC-HR. Panels correspond to post-baseline visits: **a,** Day 5; **b,** Day 14; **c,** Day 34.

**Supplementary Table 1.** Clinical Study Participant Demographics.

| **Clinical Trials.gov study number** | **Clinical Study Design** | **Clinical Study Population** | **Clinical Study Duration** | **Biomarker Study Population** | **SARS-CoV-2 Variant** | **Serostatus** |  |  | **Proteomic Assessment Post-QC** | **Clinical Labs Assessment** |
|---|---|---|---|---|---|---|---|---|---|---|
| EPIC-HR<br>NCT04960202<br>(1) | Phase 2/3 double-blind, 1:1 randomized placebo controlled | Unvaccinated high-risk adults | July 16 to December 9, 2021 | mITT2<br>n= 2091 participants (1038 NVM-r; 1053 Pbo) | Delta (98.9%)<br>X (%) (3) | IgG Anti - S | IgG Anit-N | Participant No, | 1092 participants (544 NVM-r; 548 Pbo)<br>cardiovascular disease (n=351), obesity (n=376), age >65 (n=36), diabetes (n=130) | 2091 participants (1038 NVM-r; 1053 Pbo)<br>cardiovascular disease (n=677), obesity (n=747), age >65 (n=236), diabetes (n=226) |
|  |  |  |  |  |  | N/A | N/A | 13 |  |  |
|  |  |  |  |  |  | - | - | 461 |  |  |
|  |  |  |  |  |  | - | + | 38 |  |  |
|  |  |  |  |  |  | + | - | 274 |  |  |
|  |  |  |  |  |  | + | + | 306 |  |  |
| EPIC-SR<br>NCT05011513 (2) | Phase 2/3 double-blind, 1:1 randomized placebo controlled | Standard-risk or fully vaccinated high-risk adults | August 25, 2021, to July 25, 2022 | mITT1-inclusive of only vaccinated high-risk participants<br>n=631 (317 NVM-r; 314 Pbo) | Delta (100%) (enrolled in 2021) (3) | IgG Anti - S | IgG Anit-N | Participant No, | 307 participants (150 NVM-r; 157 Pbo)<br>cardiovascular disease (n=119), obesity (n=162), age >65 (n=36), diabetes (n=43) | 631 vaccinated high-risk participants (317 NVM-r; 314 Pbo)<br>cardiovascular disease (n=162), obesity (n=227), age >65 (n=54), diabetes (n=66) |
|  |  |  |  |  |  | N/A | N/A | 13 |  |  |
|  |  |  |  |  |  | - | - | 6 |  |  |
|  |  |  |  |  |  | - | + | 0 |  |  |
|  |  |  |  |  |  | + | - | 222 |  |  |
|  |  |  |  |  |  | + | + | 79 |  |  |

**Supplementary Table 2.** Published COVID signatures.

| **name** | **direction** | **group** | **pmid** | **genes** |
|---|---|---|---|---|
| filbin_covid_UP | UP | COVID Signature | PMID 33969320 | ACAA1;ACP5;ACY1;ADA;ADCYAP1R1;ADH4;AGER;AGR2;AGRN;AHCY;ALDH1A1;AMBN;AMY2A;AMY2B;ANGPTL1;ANGPTL2;ANXA5;APBB1IP;ARHGAP1;ARSA;ARSB;ATP6AP2;ATXN10;B4GALT1;BACH1;BAX;BLMH;BRK1;BST2;BTN3A2;C19orf12;C1QA;C1QTNF1;C2;C4BPB;CA11;CANT1;CAPG;CASP1;CASP8;CCL2;CCL5;CCL7;CCL8;CD14;CD274;CD300E;CD38;CD48;CD70;CDH2;CDHR2;CDHR5;CDKN1A;CEACAM1;CELA3A;CES1;CKAP4;CLEC11A;CLEC4G;CLEC6A;CLPS;CLTA;CNDP1;CPA1;CPPED1;CREG1;CRH;CRIM1;CSF1;CTRB1;CTRC;CTSC;CTSH;CTSL;CTSO;CXCL10;CXCL11;CXCL13;DCTN2;DCTPP1;DCXR;DDAH1;DFFA;DKK1;DKK3;DKKL1;DNAJB1;DPP7;DPY30;EGFR;EIF4G1;ELOA;ENO1;ENO2;ENTPD5;ENTPD6;ERBB3;ESM1;EZR;F7;F9;FBP1;FCRL2;FCRLB;FKBP4;FKBP5;FMR1;FOLR2;FOSB;FUCA1;FURIN;FUS;FUT3_FUT5;GAL;GALNT2;GBP2;GFER;GFOD2;GGH;GGT1;GLB1;GLO1;GNE;GNLY;GOLM2;GPKOW;GRN;GRPEL1;GZMA;GZMB;GZMH;HCLS1;HEXIM1;HLA-E;HMOX1;HPCAL1;HS3ST3B1;HS6ST1;HSD11B1;HSPA1A;HSPB1;HTRA2;ICAM4;IFNG;IFNGR2;IFNL1;IFNLR1;IL12RB1;IL13RA1;IL15;IL17RB;IL18;IL18R1;IL1RN;IL5RA;IL7;IMPA1;INHBC;IRAK1;ITIH3;JUN;KDR;KRT18;KRT19;KYNU;LAG3;LAMP2;LAMP3;LAP3;LBP;LBR;LDLR;LEP;LGALS8;LGALS9;LGMN;LHPP;LIFR;LILRA2;LILRA5;LILRB1;LILRB2;LILRB4;LPO;LRIG1;LTA4H;LXN;MAD1L1;MAEA;MAPK9;MATN3;MCFD2;MDK;MERTK;MET;METAP2;MFGE8;MPHOSPH8;MZB1;NADK;NAMPT;NBN;NCAN;NELL1;NID1;NID2;NOMO1;NOTCH1;NPM1;NT5E;NUB1;NUDC;NUDT5;OGFR;OXT;PAG1;PARK7;PARP1;PCDH1;PCSK9;PDCD5;PDGFC;PLA2G15;PLA2G2A;PLAT;PLXNB2;PNPT1;PODXL2;POLR2F;PPCDC;PPP3R1;PQBP1;PRDX1;PROK1;PRTN3;PSIP1;PSME1;PSME2;PTS;PTX3;PVR;PXN;QDPR;RBKS;RCOR1;RET;RIGI;RRM2;RRM2B;S100A11;S100A4;SAMD9L;SCG3;SCLY;SCRN1;SEMA4C;SEMA4D;SERPINB8;SERPINB9;SERPINE1;SETMAR;SF3B4;SFTPA1;SFTPA2;SHMT1;SIAE;SIGLEC1;SIGLEC5;SLAMF6;SLAMF7;SLC39A14;SMOC1;SMPD1;SMPDL3A;SOD2;SORD;SRP14;ST3GAL1;ST6GAL1;TCN2;TGFBI;THOP1;THPO;TIMP3;TINAGL1;TLR3;TMSB10;TNF;TNF;TNF;TNF;TNFRSF8;TNFSF10;TNFSF13;TNFSF13B;TNFSF14;TPP1;TRIAP1;TRIM21;TXLNA;TXNDC15;TXNRD1;TYMP;UMOD;UXS1;VMO1;VSIG4;VWA1;VWF;WARS1;ZBTB16;ZBTB17 |
| filbin_covid_DN | DN | COVID Signature | PMID 33969320 | ACVRL1;ADAM15;ADAM22;ADAM23;ADAMTS15;ADGRB3;ADGRG2;AFP;ALCAM;ALDH3A1;AMIGO2;ANGPT2;ANGPTL7;AOC3;APOH;APOM;AXL;BAMBI;BMP4;BOC;CA12;CA14;CA6;CCDC80;CCL14;CCL16;CCL17;CCL21;CCL24;CCL28;CCN1;CCN3;CD109;CD160;CD163;CD1C;CD200;CD207;CD209;CD244;CD276;CD28;CD300LF;CD300LG;CD302;CD33;CD34;CD46;CD5;CD55;CD58;CD6;CD83;CD93;CD99;CDH1;CDH17;CDH3;CDH5;CDH6;CDNF;CDON;CEACAM8;CGA;CHGB;CHL1;CHRDL2;CLC;CLEC10A;CLEC14A;CLEC4A;CLEC4D;CLEC7A;CLMP;CLSTN2;CNTN1;CNTN2;CNTN4;CNTN5;CNTNAP2;COL18A1;COL1A1;COL4A1;COL6A3;COL9A1;COLEC12;COMP;CPM;CR2;CRTAC1;CSF2RA;CTSB;DDR1;DLK1;DPP10;DRAXIN;DSC2;DSG2;DSG3;DSG4;DTX3;EDA2R;EDAR;EDIL3;EFEMP1;ENG;ENPP2;EPHA1;ERBB2;EREG;ESAM;FABP2;FAM3B;FAM3C;FAP;FAS;FASLG;FCER2;FCGR2A;FCRL3;FGF23;FGF5;FGFBP1;FLRT2;FLT3LG;GDF2;GFRA2;GFRA3;GGT5;GH1;GHRL;GPNMB;GUCA2A;HPGDS;HSP90B1;HSPG2;HYOU1;ICAM5;ICOSLG;IFNGR1;IGF1R;IGF2R;IGFBP7;IGFBPL1;IL10RB;IL17A;IL17D;IL17RA;IL1R1;IL1R2;IL1RAP;IL20;IL5;IL6ST;IL7R;ITGA11;ITGA5;ITGAV;ITGB1;ITGB2;ITGB6;ITGB7;JAM2;KIR2DL3;KIT;KLK1;KLK11;KLK13;KLK4;KLK6;KLK8;KLRB1;L1CAM;LAMA4;LAYN;LCN2;LGALS4;LGALS7_LGALS7B;LILRB5;LPL;LRP11;LRRN1;LY75;LYPD3;MASP1;MATN2;MCAM;MDGA1;MEGF10;MFAP5;MIA;MILR1;MMP12;MMP13;MMP7;MMP9;MOG;MSMB;MUC16;NBL1;NCAM2;NCS1;NECTIN4;NPDC1;NPPB;NPPB;NPPC;NPTX1;NRP1;NTRK2;NTRK3;OGN;PAPPA;PCOLCE;PDCD1;PDGFRB;PEAR1;PIK3IP1;PLTP;PLXDC1;PRL;PRSS27;PRTG;PSG1;PTGDS;PTPRM;PTPRN2;PTPRS;QPCT;REG4;RELT;RGMA;RGMB;ROBO1;ROBO2;ROR1;RTBDN;S100P;SCARA5;SCARF1;SCARF2;SCGB1A1;SELP;SELPLG;SERPINA9;SERPINB5;SEZ6L2;SFTPD;SIT1;SMAD5;SMOC2;SORCS2;SPARCL1;SPINK5;SPINT2;SPON1;SUMF2;SUSD2;TAFA5;TFF1;TFF2;TFF3;TGFA;TGFBR2;TGFBR3;THBD;THBS2;THBS4;TIMD4;TMPRSS15;TMPRSS5;TNFRSF10C;TNFRSF19;TNFRSF21;TNFRSF4;TNFRSF9;TNFSF12;TNXB;TPSAB1;TREML2;TSHB;TYRO3;ULBP2;USP8;VASN;VEGFD;VNN2;WFDC12;XG |
| filbin_severe_day0_UP | UP | Disease Severity | PMID 33969320 | ACE2;ACP5;ACTA2;ACTN4;ACVRL1;ACY1;ADA;ADGRG1;ADM;AGRN;AGRP;AK1;ALDH1A1;ALDH3A1;ANGPT2;ANGPTL1;ANGPTL4;ANGPTL7;ASGR1;B4GALT1;BCAM;BLMH;BLVRB;BRK1;BTN3A2;C1QA;C1QTNF1;CA12;CA2;CALCA;CCDC80;CCL2;CCL20;CCL23;CCL7;CCN1;CCN4;CD177;CD274;CD300E;CD59;CD74;CDH2;CDHR2;CEACAM1;CEACAM8;CERT1;CGREF1;CHGB;CHI3L1;CKAP4;CLEC4D;CLEC5A;CRELD2;CRIM1;CRIP2;CSF1;CST7;CTSB;CTSC;CTSL;CX3CL1;CXCL10;CXCL13;CXCL8;CXCL8;CXCL8;CXCL8;CXCL9;DAG1;DCN;DCXR;DDAH1;DKK1;DNPH1;EDA2R;EFNA1;ENAH;EPHA2;EPS8L2;EZR;FABP1;FABP2;FABP4;FBP1;FCAR;FGR;FKBP5;FLT1;FMNL1;FSTL3;FURIN;GALNT10;GALNT2;GDF15;GOLM2;GPR37;GUSB;HAVCR2;HGF;HNMT;HSPB6;IDI2;IFNGR1;IGFBP2;IGFBPL1;IGSF3;IL15;IL18BP;IL18R1;IL1R2;IL1RL1;IL4R;IL5RA;IL6;IL6;IL6;IL6;ITGB6;KYNU;LAP3;LAYN;LBP;LBR;LCN2;LDLR;LGALS1;LGALS3;LGALS4;LGALS9;LHPP;LIF;LILRA5;LILRB4;LRIG1;LRP1;LRPAP1;LTA4H;LTBP2;LTBR;LXN;MATN2;MATN3;MB;MCFD2;MMP10;MMP3;MSR1;MUC13;MYOC;MZB1;NADK;NAMPT;NDRG1;NDUFS6;NID1;NOS1;NOS3;NOTCH3;NPDC1;NPPB;NUCB2;NUDC;OLR1;OSM;OSMR;PCDH1;PCSK9;PDGFRA;PGLYRP1;PHOSPHO1;PKLR;PLA2G2A;PLAT;PLAUR;PLXNB2;PRDX1;PRELP;PROK1;PRTN3;PTX3;PVR;RBKS;RBP2;RBP5;RETN;RNASE3;RRM2;RSPO3;S100A4;SAMD9L;SCARB2;SCG2;SCGB3A2;SCLY;SDC1;SEMA4C;SETMAR;SHMT1;SIGLEC10;SLC39A14;SNCG;SORD;SPINK1;SPINT1;SPON2;SPP1;SRP14;ST3GAL1;ST6GAL1;STC1;SULT2A1;SUSD2;TACSTD2;TBC1D17;TFF3;TGFA;TGM2;THBS2;THOP1;TIMP1;TIMP4;TINAGL1;TNC;TNFRSF10A;TNFRSF10B;TNFRSF11A;TNFRSF11B;TNFRSF12A;TNFRSF14;TNFRSF1A;TNFRSF1B;TNFRSF6B;TNFSF13;TNNI3;TPP1;TXNDC15;TXNDC5;TYMP;ULBP2;VCAN;VNN2;VSIG4;VWA1;VWF;WARS1;WFDC2 |
| filbin_severe_day0_DN | DN | Disease Severity | PMID 33969320 | APOM;CA6;CCL17;FASLG;FETUB;IGFBP3;OMG;PROC;SEMA4D;TNFSF12 |
| filbin_severe_day3_UP | UP | Disease Severity | PMID 33969320 | ABL1;ACAN;ACE2;ACP5;ACTA2;ACTN4;ACVRL1;ADAM8;ADAMTS15;ADAMTS8;ADGRE2;ADGRE5;ADGRG1;ADM;AGRN;AGRP;AKT3;AMN;ANGPT2;ANGPTL2;ANGPTL3;ANGPTL4;ANXA11;APOH;ARHGAP25;ARHGEF12;ARSA;ARSB;ARTN;ASGR1;ATP5IF1;ATP5PO;ATP6AP2;ATXN10;AXIN1;AZU1;B4GALT1;B4GAT1;BACH1;BANK1;BCAM;BCL2L11;BCR;BGN;BIN2;BIRC2;BLMH;BMP6;BRK1;BSG;BST2;BTN2A1;BTN3A2;C1QA;C1QTNF1;C2CD2L;CA12;CA13;CA9;CALB1;CALCA;CALCOCO1;CANT1;CASP2;CCDC80;CCL14;CCL15;CCL19;CCL2;CCL20;CCL21;CCL23;CCL3;CCL4;CCL7;CCL8;CCN1;CCN3;CCN4;CD14;CD164;CD177;CD209;CD27;CD274;CD300C;CD300E;CD300LF;CD300LG;CD302;CD38;CD4;CD40;CD40LG;CD46;CD48;CD55;CD59;CD69;CD74;CD79B;CD93;CD99;CD99L2;CDC27;CDCP1;CDH1;CDH2;CDH3;CDHR2;CDKN1A;CDKN2D;CEACAM1;CEACAM21;CEACAM8;CEP20;CEP85;CERT1;CES2;CFC1;CGREF1;CHI3L1;CHMP1A;CHRDL1;CHRDL2;CKAP4;CLC;CLEC11A;CLEC14A;CLEC1B;CLEC4D;CLEC5A;CLEC6A;CLEC7A;CLIP2;CLPP;CLPS;CLSTN2;CNPY4;CNST;CNTNAP2;COL18A1;COL1A1;COL4A1;COL6A3;COLEC12;CORO1A;COX5B;CPA1;CPB1;CPE;CPM;CPVL;CRACR2A;CREG1;CRELD2;CRIM1;CRIPTO;CRKL;CRTAM;CSF1;CST3;CST5;CST6;CST7;CTF1;CTSB;CTSC;CTSD;CTSL;CTSO;CTSS;CTSZ;CX3CL1;CXADR;CXCL1;CXCL10;CXCL11;CXCL12;CXCL13;CXCL16;CXCL17;CXCL6;CXCL8;CXCL8;CXCL8;CXCL8;CXCL9;DAB2;DAG1;DAPP1;DBNL;DCBLD2;DCN;DDAH1;DDR1;DECR1;DEFA1_DEFA1B;DIABLO;DKK1;DKK3;DKKL1;DLL1;DNAJA2;DNMBP;DOK2;DPP10;DRAXIN;DRG2;DSC2;DTX3;EBAG9;EDA2R;EDIL3;EFNA1;EFNA4;EGF;EGFL7;EIF4G1;ENAH;ENPP2;ENPP7;ENTPD5;EPHA2;EPHB4;EPS8L2;ERBIN;ERP44;ESAM;ESM1;EZR;F11R;F2R;FABP4;FAM3B;FAM3C;FAS;FCAR;FCER2;FCRL2;FCRL5;FCRLB;FGF21;FGFBP1;FGFR2;FGR;FKBP5;FKBP7;FLI1;FLRT2;FLT1;FMNL1;FMR1;FOLR1;FOXO1;FRZB;FST;FSTL3;FUCA1;FURIN;FUT3_FUT5;FXN;FXYD5;FYB1;GALNT10;GALNT2;GAS6;GCG;GDF15;GDF2;GFRA1;GGH;GLB1;GNLY;GOLM2;GOPC;GP6;GPC1;GPR37;GRAP2;GRN;GUCA2A;GUSB;GYS1;HAVCR1;HAVCR2;HGF;HLA-E;HPCAL1;HS3ST3B1;HS6ST1;HSPB1;HSPB6;HSPG2;HYOU1;ICA1;ICAM1;ICAM2;ICAM5;IDI2;IFNGR1;IFNGR2;IGF1R;IGFBP2;IGFBP4;IGFBP7;IGFBPL1;IGSF3;IGSF8;IKBKG;IL10RB;IL12RB1;IL13RA1;IL15;IL15RA;IL17C;IL18;IL18BP;IL18R1;IL19;IL1R1;IL1R2;IL1RL1;IL1RL2;IL24;IL2RA;IL4R;IL5RA;IL6;IL6;IL6;IL6;IL7;INHBC;INPPL1;IPCEF1;IQGAP2;IRAG2;IRAK1;IRAK4;ISM1;ITGB1BP1;ITGB1BP2;ITGB5;ITGB6;ITIH3;JAM2;KAZALD1;KIFBP;KLRB1;KLRD1;LAG3;LAIR1;LAMA4;LAT;LAT2;LAYN;LBP;LBR;LCN2;LDLR;LGALS1;LGALS8;LGALS9;LGMN;LIF;LILRA5;LILRB4;LPL;LPO;LRIG1;LRP1;LRP11;LRPAP1;LTBP2;LTBP3;LTBR;LY96;LYN;MANF;MANSC1;MAP2K6;MAP3K5;MAP4K5;MASP1;MATN2;MATN3;MAVS;MB;MCFD2;MDK;MED18;MEPE;MESD;MET;METAP1D;MFGE8;MGLL;MICB_MICA;MITD1;MMP10;MMP12;MMP13;MMP7;MPI;MPIG6B;MSMB;MSR1;MUC13;MZB1;MZT1;NADK;NAMPT;NBL1;NCK2;NDRG1;NDUFS6;NECTIN2;NECTIN4;NEFL;NFASC;NFATC1;NID1;NOMO1;NOS1;NOS3;NPDC1;NPPB;NPPC;NRP1;NRP2;NUCB2;NUDC;OGN;OLR1;OMD;OSM;OSMR;OXT;P4HB;PADI2;PAM;PAPPA;PCDH1;PCDH17;PCSK9;PDGFRA;PDLIM7;PDP1;PECAM1;PFKFB2;PGF;PGLYRP1;PHOSPHO1;PI3;PIGR;PILRA;PILRB;PLA2G15;PLA2G1B;PLA2G2A;PLA2G4A;PLAT;PLAU;PLAUR;PLXNA4;PLXNB2;PLXNB3;PMVK;PNPT1;PODXL2;PON2;PPIB;PPP1R12A;PPP1R9B;PRCP;PRDX3;PREB;PRKAR1A;PRKRA;PRL;PRSS2;PRTG;PRTN3;PSRC1;PTN;PTPN1;PTPN6;PTPRF;PTPRN2;PTX3;PVALB;PVR;QPCT;RAB37;RAB6A;RARRES1;RARRES2;REG1A;REG1B;REG3A;RELT;REN;RETN;RGMB;RHOC;RIGI;RNASE3;RNASET2;RRM2;RSPO1;RSPO3;RTBDN;RTN4R;SAMD9L;SCAMP3;SCARB2;SCARF1;SCG2;SCGB1A1;SCGB3A2;SDC1;SELE;SELP;SEMA3F;SEMA4C;SEMA7A;SEPTIN9;SERPINA11;SERPINA9;SFRP1;SH2B3;SIAE;SIGLEC1;SIGLEC10;SIGLEC7;SIGLEC9;SIRPA;SIRPB1;SKAP2;SLAMF6;SLAMF7;SLAMF8;SLC27A4;SLC39A14;SLITRK2;SMAD1;SMOC1;SMOC2;SMPD1;SNAP23;SNAP29;SNCG;SNX9;SORT1;SOST;SPINK1;SPINT1;SPINT2;SPOCK1;SPON1;SPON2;SPP1;SPRY2;SRC;SRP14;SRPK2;ST3GAL1;ST6GAL1;STAT5B;STC1;STC2;STK4;STX4;STX6;STX8;STXBP3;SULT1A1;SUMF2;TACC3;TACSTD2;TANK;TARBP2;TBC1D23;TBC1D5;TBCB;TBCC;TBL1X;TDRKH;TFF1;TFF2;TFF3;TFPI;TFPI2;TGFA;TGFB1;TGFBI;TGFBR2;TGFBR3;THBD;THBS2;TIA1;TIE1;TIMD4;TIMP1;TIMP3;TINAGL1;TJAP1;TNC;TNF;TNF;TNF;TNF;TNFRSF10A;TNFRSF10B;TNFRSF10C;TNFRSF11A;TNFRSF11B;TNFRSF12A;TNFRSF13B;TNFRSF13C;TNFRSF14;TNFRSF19;TNFRSF1A;TNFRSF1B;TNFRSF4;TNFRSF6B;TNFRSF9;TNFSF13;TNFSF13B;TNFSF14;TNNI3;TP53;TPP1;TRAF2;TREM2;TRIM5;TSPAN1;TXLNA;TXNDC15;TXNDC5;ULBP2;USO1;USP8;UXS1;VASN;VCAM1;VCAN;VEGFA;VMO1;VNN2;VPS53;VSIG4;VSIR;VSTM1;VWA1;VWF;WASF1;WFDC2;XCL1;YES1;YTHDF3;ZBTB16 |
| filbin_severe_day3_DN | DN | Disease Severity | PMID 33969320 | ADAMTS13;APOM;CA6;CBLN4;CKMT1A_CKMT1B;CNTN1;CRTAC1;CTRC;CTSF;DNER;DPEP2;DSG3;EGFR;ENPP5;FABP2;FETUB;GPA33;ITGA11;KDR;KIT;KITLG;KLK8;LRRN1;MSTN;NCAM1;NCAM2;NTRK2;NTRK3;OBP2B;PON3;PROC;RGMA;SPINK6;SSC4D;TMPRSS5;TSHB;VEGFD;VWC2;WFIKKN1;XPNPEP2 |
| filbin_severe_day7_UP | UP | Disease Severity | PMID 33969320 | ABL1;ACAN;ACE2;ACP5;ACTA2;ACTN4;ACVRL1;ADA2;ADAM22;ADAM8;ADAMTS15;ADAMTS16;ADGRB3;ADGRE2;ADGRE5;ADGRG1;ADM;AGRN;AGRP;ALCAM;AMBP;AMIGO2;AMN;ANG;ANGPT2;ANGPTL1;ANGPTL2;ANGPTL3;ANGPTL4;ANXA10;ANXA11;APOH;APP;ARHGAP25;ARHGEF12;ARSA;ARSB;ARTN;ASGR1;ATP5IF1;ATP5PO;ATP6AP2;AXIN1;AXL;AZU1;B4GALT1;B4GAT1;BACH1;BAIAP2;BAMBI;BANK1;BCAM;BCL2L11;BCR;BGN;BMP6;BSG;BST1;BST2;BTN2A1;BTN3A2;C1QA;C1QTNF1;C2;C2CD2L;CA11;CA12;CA13;CA9;CALB1;CALCA;CALCOCO1;CANT1;CASP2;CBLIF;CCDC80;CCL13;CCL14;CCL15;CCL17;CCL18;CCL19;CCL2;CCL20;CCL21;CCL22;CCL23;CCL25;CCL28;CCL3;CCL4;CCL7;CCL8;CCN1;CCN2;CCN3;CCN4;CCN5;CD14;CD160;CD163;CD164;CD177;CD200;CD209;CD27;CD274;CD276;CD300C;CD300E;CD300LF;CD300LG;CD302;CD38;CD4;CD40;CD46;CD48;CD55;CD59;CD69;CD74;CD79B;CD93;CD99;CD99L2;CDC27;CDCP1;CDH1;CDH2;CDH3;CDH6;CDHR2;CDKN1A;CDKN2D;CDNF;CDSN;CEACAM1;CEACAM21;CEACAM8;CEP20;CEP85;CERT1;CES1;CES2;CFC1;CGREF1;CHGB;CHI3L1;CHRDL1;CHRDL2;CKAP4;CLEC11A;CLEC14A;CLEC1A;CLEC1B;CLEC4A;CLEC4D;CLEC5A;CLEC6A;CLEC7A;CLMP;CLPP;CLPS;CLSTN2;CNPY4;CNST;CNTNAP2;COL18A1;COL1A1;COL4A1;COL6A3;COLEC12;CORO1A;COX5B;CPA1;CPA2;CPB1;CPE;CPM;CPVL;CPXM1;CRACR2A;CREG1;CRELD2;CRHBP;CRIM1;CRIP2;CRIPTO;CRKL;CRNN;CSF1;CST3;CST5;CST6;CST7;CTF1;CTRB1;CTSB;CTSC;CTSD;CTSH;CTSL;CTSO;CTSS;CTSZ;CX3CL1;CXADR;CXCL1;CXCL10;CXCL11;CXCL12;CXCL13;CXCL16;CXCL17;CXCL6;CXCL8;CXCL8;CXCL8;CXCL8;CXCL9;DAB2;DAG1;DBNL;DCN;DDAH1;DDR1;DECR1;DEFA1_DEFA1B;DEFB4A_DEFB4B;DIABLO;DKK1;DKK3;DKKL1;DLK1;DLL1;DNAJA2;DNMBP;DOK2;DPP10;DPP7;DRAXIN;DRG2;DSC2;DTX3;EBAG9;EBI3_IL27;EDA2R;EDAR;EDIL3;EFEMP1;EFNA1;EFNA4;EGFL7;EIF4G1;ENAH;ENPP2;ENPP7;ENTPD5;EPHA2;EPHB4;EPS8L2;ERBIN;ERP44;ESAM;ESM1;EZR;F11R;F2R;F7;F9;FABP4;FAM3B;FAM3C;FAS;FCAR;FCER2;FCGR2A;FCRL2;FCRL5;FCRLB;FGF21;FGF5;FGFBP1;FGFR2;FGR;FKBP5;FKBP7;FLI1;FLRT2;FLT1;FMNL1;FOLR1;FOLR2;FOXO1;FRZB;FST;FSTL3;FUCA1;FURIN;FUT3_FUT5;FXN;FXYD5;FYB1;GALNT10;GALNT2;GAS6;GCG;GCNT1;GDF15;GDF2;GFRA1;GGH;GGT1;GGT5;GH1;GLB1;GNLY;GOLM2;GOPC;GP1BA;GP6;GPC1;GPR37;GRAP2;GRN;GUCA2A;GUSB;GYS1;HAVCR1;HAVCR2;HGF;HLA-E;HNMT;HPCAL1;HS3ST3B1;HS6ST1;HSPB1;HSPB6;HSPG2;HYOU1;ICA1;ICAM1;ICAM2;ICAM5;IDI2;IFNGR1;IFNGR2;IFNLR1;IGF1R;IGF2R;IGFBP2;IGFBP4;IGFBP7;IGFBPL1;IGSF3;IGSF8;IKBKG;IL10RB;IL11;IL12RB1;IL13RA1;IL15;IL15RA;IL17C;IL17D;IL18;IL18BP;IL18R1;IL19;IL1R1;IL1R2;IL1RL1;IL1RL2;IL24;IL2RA;IL4R;IL5RA;IL6;IL6;IL6;IL6;IL6ST;INPPL1;IPCEF1;IQGAP2;IRAG2;IRAK1;IRAK4;ISM1;ITGB1BP2;ITGB2;ITGB5;ITGB6;ITIH3;JAM2;JCHAIN;KAZALD1;KIFBP;KIR3DL1;KLRB1;LAG3;LAIR1;LAMA4;LAT;LAT2;LAYN;LBP;LBR;LCN2;LDLR;LGALS1;LGALS8;LGALS9;LGMN;LIF;LIFR;LILRA5;LILRB1;LILRB2;LILRB4;LPL;LPO;LRIG1;LRP1;LRP11;LRPAP1;LTBP2;LTBP3;LTBR;LY6D;LY9;LY96;LYN;MANF;MANSC1;MAP2K6;MAP4K5;MARCO;MATN2;MATN3;MAVS;MB;MCFD2;MDK;MED18;MEPE;MESD;MET;METAP1D;MFGE8;MGLL;MICB_MICA;MILR1;MITD1;MLN;MME;MMP10;MMP12;MMP13;MMP7;MPI;MPIG6B;MSMB;MSR1;MUC13;MUC16;MZB1;MZT1;NADK;NAMPT;NBL1;NCK2;NCR1;NDRG1;NDUFS6;NECTIN2;NECTIN4;NEFL;NELL1;NELL2;NFASC;NFATC1;NID1;NID2;NOMO1;NOS1;NOS3;NOTCH1;NOTCH3;NPDC1;NPPB;NPPB;NPPC;NPY;NRP1;NRP2;NT5E;NTF3;NUCB2;NUDC;OGN;OLR1;OMD;OPTC;OSCAR;OSM;OSMR;OXT;P4HB;PADI2;PAEP;PAM;PAPPA;PCDH1;PCDH17;PCSK9;PDCD1;PDCD1LG2;PDGFC;PDGFRA;PDLIM7;PECAM1;PFKFB2;PGF;PGLYRP1;PHOSPHO1;PI3;PIGR;PIK3IP1;PILRA;PILRB;PLA2G10;PLA2G15;PLA2G1B;PLA2G2A;PLA2G4A;PLAT;PLAU;PLAUR;PLXNA4;PLXNB2;PLXNB3;PMVK;PODXL;PODXL2;PON2;PPIB;PPP1R12A;PPP1R9B;PPY;PRCP;PRDX3;PREB;PRELP;PRKAR1A;PRKRA;PRL;PRSS2;PRTG;PRTN3;PSRC1;PTGDS;PTN;PTPN1;PTPN6;PTPRN2;PTX3;PVALB;PVR;QPCT;RAB6A;RARRES1;RARRES2;RBP5;REG1A;REG1B;REG3A;RELT;REN;RET;RETN;RGMB;RHOC;RNASE3;RNASET2;ROBO1;RRM2;RSPO1;RSPO3;RTBDN;RTN4R;SAMD9L;SCAMP3;SCARA5;SCARB2;SCARF1;SCARF2;SCG2;SCGB1A1;SCGB3A2;SDC1;SELE;SELP;SEMA3F;SEMA4C;SEMA7A;SEPTIN9;SERPINA11;SETMAR;SFRP1;SIAE;SIGLEC1;SIGLEC10;SIGLEC15;SIGLEC5;SIGLEC7;SIGLEC9;SIRPA;SIRPB1;SKAP2;SLAMF6;SLAMF7;SLAMF8;SLC27A4;SLC39A14;SLITRK2;SMOC1;SMOC2;SMPD1;SNAP23;SNAP29;SNCG;SNX9;SORCS2;SORT1;SOST;SPARCL1;SPINK1;SPINT1;SPINT2;SPOCK1;SPON1;SPON2;SPP1;SRP14;SRPK2;ST3GAL1;ST6GAL1;STAT5B;STC1;STC2;STX4;STX6;STX8;SULT1A1;SUMF2;TACC3;TACSTD2;TANK;TARBP2;TBC1D5;TBCB;TBCC;TBL1X;TCN2;TDRKH;TEK;TFF1;TFF2;TFF3;TFPI;TFPI2;TGFA;TGFB1;TGFBI;TGFBR2;TGFBR3;THBD;THBS2;THPO;THY1;TIA1;TIE1;TIMD4;TIMP1;TIMP3;TIMP4;TINAGL1;TJAP1;TMPRSS15;TNC;TNF;TNF;TNF;TNF;TNFRSF10A;TNFRSF10B;TNFRSF10C;TNFRSF11A;TNFRSF11B;TNFRSF12A;TNFRSF13B;TNFRSF13C;TNFRSF14;TNFRSF19;TNFRSF1A;TNFRSF1B;TNFRSF21;TNFRSF4;TNFRSF6B;TNFRSF9;TNFSF13;TNFSF13B;TNFSF14;TNNI3;TPP1;TPSAB1;TREM2;TRIM5;TSPAN1;TST;TXLNA;TXNDC15;TXNDC5;ULBP2;USO1;USP8;UXS1;VASN;VCAM1;VCAN;VEGFA;VMO1;VNN2;VPS53;VSIG4;VSIR;VSTM1;VTCN1;VWA1;VWF;WFDC2;WNT9A;XCL1;XG;YES1;YTHDF3;ZBTB16 |
| filbin_severe_day7_DN | DN | Disease Severity | PMID 33969320 | ADAMTS13;APOM;CA6;CBLN4;CKMT1A_CKMT1B;CNTN1;CRTAC1;CTSF;DNER;ENPP5;GPA33;ITGA11;KDR;KIT;KITLG;MSTN;NCAM1;NTRK2;NTRK3;OBP2B;PON3;PROC;RGMA;SPINK6;SSC4D;WFIKKN1;XPNPEP2 |
| covid_aggregate_UP | UP | COVID Signature | PMID 35145507 | CCL2;CCL7;CCL8;CD274;CXCL10;CXCL11;IFNG;IL18;IL18R1;IL1RN;IL6;LGALS9;MERTK |
| covid_aggregate_DN | DN | COVID Signature | PMID 35145507 | CCL16 |
| talla_pasc_UP | UP | PASC Signature | PMID 37296110 | ADAM8;CD300E;IL18R1;LACTB2;S100A11;STK4;TNFRSF1B;TNFRSF4;TREM2 |

**Supplementary Table 3.** Summary, Key Protein List for Treatment and HSPD Protein Directionality.

|  | **Assay** | **Treatment Response<br>(HR: HR UnVaccinated)** | **Treatment Response<br>(SR: HR Vaccinated)** | **Baseline Severity Association** | **Tiemcourse Severity Association** | **PASC** |
|---|---|---|---|---|---|---|
| **Treatment** | CD274 (PD-L1) | ● ↓ | □ | ○ ↑ | ● ↑ | ✓ |
|  | CXCL10 | ● ↓ | □ | ○ ↑ | ● ↑ | □ |
|  | IFNG | ● ↓ | □ | □ | ● ↑ | ✓ |
|  | CCL7 | ● ↓ | ● ↓ | ○ ↑ | ● ↑ | □ |
| **Recovery** | ACE2 | ● ↑ | ● ↑ | □ | □ | □ |
|  | IL10 | ● ↓ | ● ↓ | □ | ● ↑ | ✓ |
|  | C1QA | ● ↓ | ● ↓ | ○ ↑ | ● ↑ | ✓ |
|  | IL1RN | ● ↓ | □ | □ | ● ↑ | ✓ |
|  | CSF1 | ● ↓ | □ | ○ ↑ | ● ↑ | ✓ |
| **Progression** | CTSF | ● ↑ | □ | □ | ● ↓ | ✓ |
|  | CCL2 | ● ↓ | □ | ○ ↑ | ● ↑ | ✓ |
|  | TNFRSF1A | ● ↓ | □ | □ | ● ↑ | ✓ |
|  | TNFRSF1B | ● ↓ | □ | □ | ● ↑ | ✓ |
|  | IL6 | ● ↓ | □ | □ | ● ↑ | ✓ |

**Supplementary Table 4.**
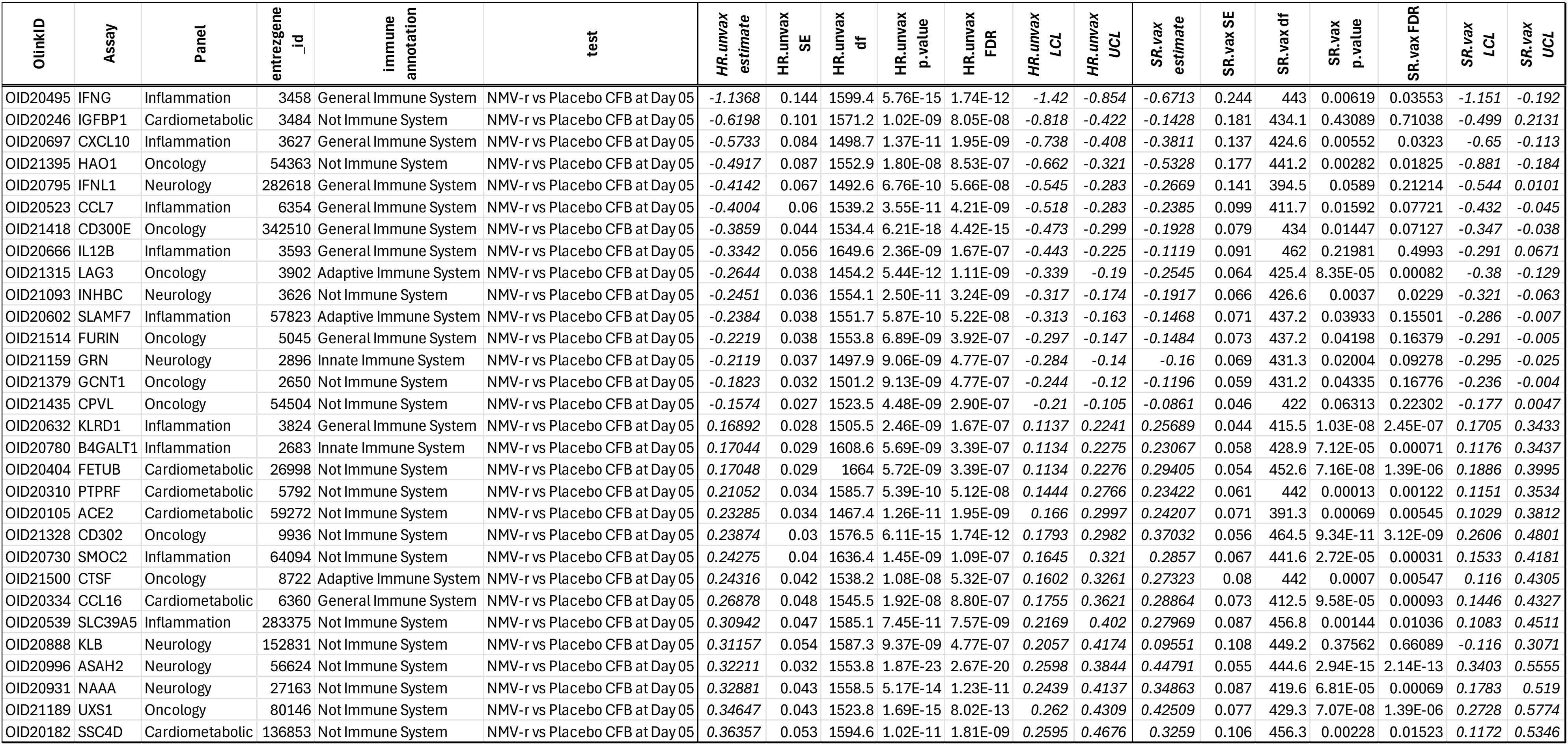
Summary Statistics for Figure 2G: Top 30 (by p-value) proteins for Day 5 Treatment Effect in EPIC-HR, sorted by placebo-adjusted effect size, cross-referenced with matching summary statistics in vaccinated EPIC-SR

**Supplementary Table 5.** Summary Statistics for Figure 3C: Top 30 (by p-value) proteins for association with COVID-19 disease progression (HSPD in placebo), sorted by effect size (log_e_ Hazard Ratio per NPX unit) and cross-referenced with summary statistics for Symptom Resolution in EPIC-HR placebo, and Day 5 placebo-adjusted treatment effects in EPIC-HR and high-risk vaccinated EPIC-SR, respectively

| **OlinkID** | **Assay** | **Panel** | **entrezgene_id** | **immune annotation** | ***HR.unvax Pbo Hosp.Death estimate*** | **HR.unvax Pbo Hosp.Death SE** | ***HR.unvax Pbo Hosp.Death LCL*** | ***HR.unvax Pbo Hosp.Death UCL*** | **HR.unvax Pbo Hosp.Death p.value** | **HR.unvax Pbo Hosp.Death FDR** | ***HR.unvax Pbo Symptom Res estimate*** | **HR.unvax Pbo Symptom Res SE** | **HR.unvax Pbo Symptom Res p.value** | **HR.unvax Pbo Symptom Res FDR** | ***HR.unvax Pbo Symptom Res LCL*** | ***HR.unvax Pbo Symptom Res UCL*** | ***HR.unvax NMV-r vs Pbo, CFB D5 estimate*** | **HR.unvax NMV-r vs Pbo, CFB D5 SE** | **HR.unvax NMV-r vs Pbo, CFB D5 p.value** | **HR.unvax NMV-r vs Pbo, CFB D5 FDR** | ***HR.unvax NMV-r vs Pbo, CFB D5 LCL*** | ***HR.unvax NMV-r vs Pbo, CFB D5 UCL*** | ***SR.vax NMV-r vs Pbo, CFB D5 estimate*** | **SR.vax NMV-r vs Pbo, CFB D5 SE** | **SR.vax NMV-r vs Pbo, CFB D5 p.value** | **SR.vax NMV-r vs Pbo, CFB D5 FDR** | ***SR.vax NMV-r vs Pbo, CFB D5 LCL*** | ***SR.vax NMV-r vs Pbo, CFB D5 UCL*** |
|---|---|---|---|---|---|---|---|---|---|---|---|---|---|---|---|---|---|---|---|---|---|---|---|---|---|---|---|---|
| OID20596 | KRT19 | Inflammation | 3880 | Not Immune System | *0.6627* | 0.137 | *0.395* | *0.9305* | 1.23E-06 | 0.00027 | *-0.1822* | 0.05 | 0.00026 | 0.0316 | *-0.28* | *-0.0844* | *-0.2345* | 0.062 | 0.00017 | 0.00202 | *-0.3563* | *-0.1126* | *-0.326* | 0.1027 | 0.0016 | 0.0114 | *-0.528* | *-0.124* |
| OID20795 | IFNL1 | Neurology | 282618 | General Immune System | *0.6921* | 0.165 | *0.37* | *1.0147* | 2.60E-05 | 0.00137 | *-0.2266* | 0.063 | 0.00033 | 0.0337 | *-0.35* | *-0.1028* | *-0.4142* | 0.067 | 6.76E-10 | 5.66E-08 | *-0.545* | *-0.2834* | *-0.2669* | 0.1409 | 0.0589 | 0.2121 | *-0.5438* | *0.0101* |
| OID20178 | NADK | Cardiometabolic | 65220 | Not Immune System | *0.6927* | 0.161 | *0.377* | *1.0088* | 1.75E-05 | 0.00131 | *-0.1432* | 0.051 | 0.00474 | 0.0978 | *-0.243* | *-0.0438* | *-0.266* | 0.066 | 5.64E-05 | 0.00079 | *-0.3951* | *-0.1368* | *-0.2886* | 0.1204 | 0.0169 | 0.0809 | *-0.5252* | *-0.052* |
| OID20700 | IL1RN | Inflammation | 3557 | General Immune System | *0.8015* | 0.183 | *0.443* | *1.1604* | 1.20E-05 | 0.00112 | *-0.2118* | 0.055 | 0.00013 | 0.028 | *-0.32* | *-0.1035* | *-0.3952* | 0.078 | 4.33E-07 | 1.23E-05 | *-0.5479* | *-0.2424* | *-0.2807* | 0.1369 | 0.0409 | 0.1603 | *-0.5497* | *-0.012* |
| OID20491 | CSF3 | Inflammation | 1440 | General Immune System | *0.8925* | 0.213 | *0.476* | *1.309* | 2.67E-05 | 0.00137 | *-0.0748* | 0.075 | 0.31855 | 0.6 | *-0.222* | *0.07221* | *-0.1898* | 0.055 | 0.00055 | 0.00561 | *-0.2972* | *-0.0823* | *-0.2883* | 0.103 | 0.0053 | 0.0314 | *-0.4907* | *-0.086* |
| OID20420 | IL10RA | Inflammation | 3587 | General Immune System | *0.9282* | 0.218 | *0.501* | *1.3555* | 2.06E-05 | 0.00137 | *-0.0188* | 0.091 | 0.83628 | 0.9232 | *-0.197* | *0.15965* | *-0.0027* | 0.029 | 0.92469 | 0.96746 | *-0.059* | *0.0536* | *0.006* | 0.0799 | 0.9399 | 0.9796 | *-0.151* | *0.1631* |
| OID21276 | IL6 | Oncology | 3569 | General Immune System | *0.9305* | 0.158 | *0.62* | *1.2409* | 4.20E-09 | 5.99E-06 | *-0.1592* | 0.044 | 0.00028 | 0.0316 | *-0.245* | *-0.0734* | *-0.4228* | 0.084 | 4.77E-07 | 1.33E-05 | *-0.5868* | *-0.2588* | *-0.2838* | 0.164 | 0.0843 | 0.272 | *-0.6062* | *0.0386* |
| OID21017 | EZR | Neurology | 7430 | General Immune System | *1.0224* | 0.245 | *0.542* | *1.5025* | 3.00E-05 | 0.00147 | *-0.296* | 0.118 | 0.01233 | 0.1466 | *-0.528* | *-0.0642* | *-0.0756* | 0.034 | 0.02589 | 0.12844 | *-0.142* | *-0.0091* | *-0.0736* | 0.0633 | 0.2457 | 0.5321 | *-0.1982* | *0.0509* |
| OID20697 | CXCL10 | Inflammation | 3627 | General Immune System | *1.057* | 0.202 | *0.661* | *1.4529* | 1.67E-07 | 0.00012 | *-0.1725* | 0.045 | 0.00013 | 0.028 | *-0.261* | *-0.084* | *-0.5733* | 0.084 | 1.37E-11 | 1.95E-09 | *-0.7383* | *-0.4083* | *-0.3811* | 0.1366 | 0.0055 | 0.0323 | *-0.6497* | *-0.113* |
| OID20976 | CX3CL1 | Neurology | 6376 | General Immune System | *1.0878* | 0.262 | *0.575* | *1.6011* | 3.26E-05 | 0.00155 | *-0.2281* | 0.09 | 0.01092 | 0.1453 | *-0.404* | *-0.0525* | *-0.1247* | 0.039 | 0.00144 | 0.01275 | *-0.2013* | *-0.0481* | *-0.0363* | 0.067 | 0.5877 | 0.8166 | *-0.168* | *0.0953* |
| OID20979 | MATN3 | Neurology | 4148 | Not Immune System | *1.1117* | 0.248 | *0.626* | *1.5979* | 7.40E-06 | 0.00083 | *-0.255* | 0.083 | 0.00208 | 0.0709 | *-0.417* | *-0.0926* | *-0.0281* | 0.04 | 0.48348 | 0.69403 | *-0.1066* | *0.0505* | *-0.099* | 0.0646 | 0.1262 | 0.3561 | *-0.226* | *0.028* |
| OID20617 | CKAP4 | Inflammation | 10970 | Innate Immune System | *1.2745* | 0.264 | *0.758* | *1.7914* | 1.35E-06 | 0.00027 | *-0.2268* | 0.097 | 0.01996 | 0.1833 | *-0.418* | *-0.0358* | *-0.0754* | 0.034 | 0.02827 | 0.13535 | *-0.1427* | *-0.008* | *-0.0303* | 0.0651 | 0.6417 | 0.8482 | *-0.1582* | *0.0976* |
| OID21155 | TNFRSF1A | Neurology | 7132 | General Immune System | *1.3966* | 0.331 | *0.749* | *2.0446* | 2.39E-05 | 0.00137 | *-0.1909* | 0.111 | 0.08431 | 0.345 | *-0.408* | *0.02585* | *-0.1337* | 0.028 | 1.64E-06 | 3.89E-05 | *-0.1882* | *-0.0792* | *-0.0696* | 0.0532 | 0.1912 | 0.4592 | *-0.1742* | *0.0349* |
| OID20180 | TINAGL1 | Cardiometabolic | 64129 | Not Immune System | *1.4412* | 0.288 | *0.876* | *2.0059* | 5.67E-07 | 0.0002 | *-0.3111* | 0.102 | 0.00234 | 0.0709 | *-0.511* | *-0.1108* | *-0.092* | 0.038 | 0.01679 | 0.09415 | *-0.1674* | *-0.0166* | *-0.139* | 0.064 | 0.0305 | 0.1285 | *-0.2649* | *-0.013* |
| OID20322 | SPP1 | Cardiometabolic | 6696 | Not Immune System | *1.4574* | 0.336 | *0.799* | *2.1154* | 1.42E-05 | 0.00112 | *-0.1838* | 0.074 | 0.01255 | 0.1466 | *-0.328* | *-0.0395* | *-0.1421* | 0.042 | 0.00063 | 0.00627 | *-0.2236* | *-0.0607* | *-0.0372* | 0.0702 | 0.5967 | 0.8237 | *-0.1752* | *0.1008* |
| OID20211 | ANGPTL1 | Cardiometabolic | 9068 | Not Immune System | *1.4696* | 0.313 | *0.856* | *2.0837* | 2.73E-06 | 0.00039 | *-0.3777* | 0.1 | 0.00016 | 0.028 | *-0.574* | *-0.1819* | *-0.104* | 0.041 | 0.01067 | 0.0678 | *-0.1838* | *-0.0242* | *-0.0889* | 0.072 | 0.2179 | 0.4969 | *-0.2305* | *0.0527* |
| OID20562 | IL15 | Inflammation | 3600 | General Immune System | *1.4984* | 0.322 | *0.867* | *2.1301* | 3.33E-06 | 0.00043 | *-0.288* | 0.103 | 0.00532 | 0.1058 | *-0.491* | *-0.0855* | *-0.1417* | 0.038 | 0.00021 | 0.00245 | *-0.2164* | *-0.0669* | *-0.1167* | 0.0702 | 0.0972 | 0.2999 | *-0.2546* | *0.0213* |
| OID21145 | TNFRSF1B | Neurology | 7133 | Innate Immune System | *1.5335* | 0.362 | *0.825* | *2.2425* | 2.24E-05 | 0.00137 | *-0.2614* | 0.105 | 0.01239 | 0.1466 | *-0.466* | *-0.0565* | *-0.1645* | 0.031 | 9.08E-08 | 3.23E-06 | *-0.2246* | *-0.1044* | *-0.0663* | 0.061 | 0.2777 | 0.5709 | *-0.1863* | *0.0536* |
| OID21329 | SEMA4C | Oncology | 54910 | Not Immune System | *1.546* | 0.364 | *0.832* | *2.2601* | 2.20E-05 | 0.00137 | *-0.3162* | 0.136 | 0.02027 | 0.1847 | *-0.583* | *-0.0492* | *-0.0515* | 0.028 | 0.06265 | 0.23855 | *-0.1058* | *0.0027* | *-0.0191* | 0.059 | 0.7464 | 0.9015 | *-0.135* | *0.0968* |
| OID20967 | TNFRSF10A | Neurology | 8797 | Not Immune System | *1.6684* | 0.384 | *0.917* | *2.4201* | 1.36E-05 | 0.00112 | *-0.2738* | 0.104 | 0.00845 | 0.1241 | *-0.478* | *-0.07* | *0.0368* | 0.03 | 0.21596 | 0.462 | *-0.0215* | *0.0951* | *0.1226* | 0.0492 | 0.0131 | 0.0657 | *0.0259* | *0.2193* |
| OID20540 | BTN3A2 | Inflammation | 11118 | Adaptive Immune System | *1.8044* | 0.413 | *0.994* | *2.6144* | 1.27E-05 | 0.00112 | *-0.2866* | 0.093 | 0.00209 | 0.0709 | *-0.469* | *-0.104* | *0.0019* | 0.031 | 0.95226 | 0.97836 | *-0.059* | *0.0627* | *-0.0137* | 0.0596 | 0.8177 | 0.9297 | *-0.1309* | *0.1034* |
| OID21418 | CD300E | Oncology | 342510 | General Immune System | *1.8049* | 0.352 | *1.116* | *2.4941* | 2.85E-07 | 0.00014 | *-0.2336* | 0.077 | 0.00254 | 0.0709 | *-0.385* | *-0.0819* | *-0.3859* | 0.044 | 6.21E-18 | 4.42E-15 | *-0.4726* | *-0.2993* | *-0.1928* | 0.0785 | 0.0145 | 0.0713 | *-0.3471* | *-0.038* |
| OID20966 | CD274 | Neurology | 29126 | Adaptive Immune System | *1.8238* | 0.419 | *1.003* | *2.6447* | 1.34E-05 | 0.00112 | *-0.3176* | 0.09 | 0.00043 | 0.0359 | *-0.494* | *-0.1409* | *-0.1174* | 0.036 | 0.00104 | 0.00977 | *-0.1875* | *-0.0473* | *-0.0613* | 0.0559 | 0.2734 | 0.5659 | *-0.1713* | *0.0486* |
| OID21040 | CD74 | Neurology | 972 | Adaptive Immune System | *1.8848* | 0.421 | *1.06* | *2.71* | 7.58E-06 | 0.00083 | *-0.2391* | 0.106 | 0.02375 | 0.1978 | *-0.446* | *-0.0318* | *-0.099* | 0.034 | 0.00384 | 0.02873 | *-0.1661* | *-0.0319* | *-0.0141* | 0.0633 | 0.8233 | 0.9327 | *-0.1386* | *0.1103* |
| OID20652 | IL18R1 | Inflammation | 8809 | General Immune System | *1.9288* | 0.41 | *1.125* | *2.7327* | 2.57E-06 | 0.00039 | *-0.2457* | 0.105 | 0.01965 | 0.1817 | *-0.452* | *-0.0393* | *-0.0841* | 0.027 | 0.00207 | 0.01728 | *-0.1375* | *-0.0306* | *-0.0801* | 0.048 | 0.0959 | 0.2973 | *-0.1745* | *0.0142* |
| OID20719 | CSF1 | Inflammation | 1435 | General Immune System | *2.1267* | 0.453 | *1.238* | *3.0153* | 2.72E-06 | 0.00039 | *-0.3014* | 0.099 | 0.00232 | 0.0709 | *-0.495* | *-0.1075* | *-0.172* | 0.036 | 2.11E-06 | 4.93E-05 | *-0.2429* | *-0.1011* | *-0.1159* | 0.0705 | 0.1006 | 0.3077 | *-0.2544* | *0.0226* |
| OID21044 | GOLM2 | Neurology | 113201 | Not Immune System | *2.1269* | 0.507 | *1.134* | *3.12* | 2.69E-05 | 0.00137 | *-0.3029* | 0.121 | 0.01264 | 0.1466 | *-0.541* | *-0.0648* | *-0.0712* | 0.027 | 0.00943 | 0.0619 | *-0.125* | *-0.0175* | *-0.0319* | 0.0551 | 0.5636 | 0.8026 | *-0.1402* | *0.0765* |
| OID20638 | LAMP3 | Inflammation | 27074 | General Immune System | *2.3751* | 0.488 | *1.419* | *3.3313* | 1.12E-06 | 0.00027 | *-0.1645* | 0.069 | 0.01676 | 0.1672 | *-0.299* | *-0.0297* | *-0.1643* | 0.037 | 9.10E-06 | 0.00018 | *-0.2367* | *-0.092* | *-0.0783* | 0.061 | 0.2 | 0.4704 | *-0.1982* | *0.0416* |
| OID20990 | ASGR1 | Neurology | 432 | Not Immune System | *2.4841* | 0.591 | *1.326* | *3.6418* | 2.60E-05 | 0.00137 | *-0.3665* | 0.132 | 0.00532 | 0.1058 | *-0.624* | *-0.1088* | *0.0471* | 0.026 | 0.07029 | 0.26165 | *-0.0039* | *0.0981* | *0.1158* | 0.0461 | 0.0124 | 0.0628 | *0.0252* | *0.2064* |
| OID21467 | ADM | Oncology | 133 | Not Immune System | *3.703* | 0.878 | *1.982* | *5.424* | 2.47E-05 | 0.00137 | *-0.331* | 0.14 | 0.01795 | 0.1704 | *-0.605* | *-0.0569* | *-0.0373* | 0.021 | 0.06954 | 0.2606 | *-0.0776* | *0.003* | *0.0782* | 0.0447 | 0.0811 | 0.2647 | *-0.0097* | *0.1662* |

## Extended Data Tables: Treatment effects and incident Outcomes, per Assay

Dataset1_EPIC-HR_Treatment_Effects

Dataset2_EPIC-SR_HRVaccinated_Treatment_Effects

Dataset3_EPIC-HR_Labs_Treatment_Effects

Dataset4_EPIC-SR_Labs_Treatment_Effects

Dataset7_EPIC-HR_Olink_HospDeath

Dataset9_EPIC-HR_Labs_HospDeath

Dataset10_EPIC-SR_Labs_HospDeath

Dataset13_EPIC-HR_Olink_SymptomResolution

Dataset15_EPIC-HR_Labs_SymptomResolution

Dataset16_EPIC-SR_Labs_SymptomResolution

## Online Methods (divided by topical subheadings) Study Participants and BioSampling

Biomarker analysis, including proteomic, clinical laboratory, serostatus, and symptom assessments, were conducted on a subset of participants from the Evaluation of Protease Inhibition for COVID-19 (EPIC) High-Risk (HR) (NCT04960202) and EPIC Standard-Risk (SR) (NCT05011513) trials. The EPIC-HR trial enrolled unvaccinated adults with conditions associated with increased risk of severe COVID-19 outcomes, including cardiovascular disease, obesity, older age (≥65 years), or diabetes (14). The EPIC-SR trial included standard-risk or fully vaccinated individuals with at least one risk factor (28). A total of 3,409 participants were randomized at international sites from July 2021 to July 2022. Participants received treatment within five days of COVID-19 symptom onset and were assigned in a 1:1 ratio to receive either nirmatrelvir (300 mg) plus ritonavir (100 mg) or placebo every 12 hours for five days. The primary endpoints included COVID-19–related hospitalization or all-cause mortality by day 28, viral RNA quantification, assessment of symptom resolution, and evaluation of safety.

This analysis focused on participants who were randomly assigned and received at least one dose of study intervention. Two cohorts were evaluated (1) unvaccinated high-risk adults from the EPIC-HR mITT2 population, and (2) a subgroup of vaccinated high-risk participants from the EPIC-SR mITT1 population. For clarity, these cohorts are referred to as EPIC-HR (unvaccinated) and EPIC-SR (unvaccinated) throughout. For proteomic analysis, of the 2,851 participants who consented to biosample donation (EPIC-HR: 2,113; EPIC-SR: 738), 1,399 (EPIC-HR: 1,092 [544 NMV-r, 548 placebo]; EPIC-SR: 307 [150 NMV-r, 157 placebo]) remained after filtering for sample availability and proteomics data quality control. All EPIC-HR and EPIC-SR participants were included in clinical laboratory, serostatus, and symptom analyses (Supplementary Table 1).

### Ethics

All EPIC clinical trial participants provided written informed consent. Trial documents were submitted to an Institutional Review Board/Independent Ethics Committee (IRB/IEC) by the investigator and reviewed and approved by the IRB/IEC before the study was initiated. All participants across all sites and countries that were enrolled in the two clinical trials described in this manuscript (EPIC-HR [NCT04960202], EPIC-SR [NCT05011513], consented to the use of their virologic sequencing data (obtained from nasal or NP swabs) for all virologic assessments, blood (serum/plasma) for clinical laboratory and plasma samples for proteomics analysis as specified in the protocol at the outset of the clinical studies. All documents were submitted to the IRB/IEC by the investigator and reviewed and approved by the IRB/IEC before the study was initiated. The EPIC trials were conducted in accordance with the protocol and consensus ethical principles derived from international guidelines, including the Declaration of Helsinki Council and the Council for International Organizations of Medical Sciences International Ethical Guidelines, applicable International Council for Harmonization Good Clinical Practice Guidelines, medical device guidelines, and other applicable laws and regulations, including privacy laws.

### BioSampling Collections

Nasopharyngeal or nasal swabs were collected by healthcare professionals on days 1, 3, 5, 10, and 14, then transported at −80°C to the University of Washington Medicine Clinical Virology Laboratory for SARS-CoV-2 RNA quantification. Blood samples for routine laboratory tests and serologic analysis were collected by healthcare professionals on days 1, 5, and 14 and processed by PPD Central Laboratory Services. For proteomic analysis, blood drawn by healthcare professionals in EDTA tubes on Days 1, 5, and 14 was aliquoted into cryovials, stored at −80°C, and shipped on dry ice to OLINK laboratories in Sweden for processing.

### Proteomics Assay

A total of 1,472 unique proteins and 48 control samples were analyzed using the Olink Explore 1536 platform (Olink Proteomics AB, Uppsala, Sweden). This technology uses proximity extension assays (PEA) with four 384-plex panels targeting inflammation, oncology, cardiometabolic, and neurology proteins. Oligonucleotide-labeled monoclonal or polyclonal antibody probes, combined with Illumina adaptors, enabled high-sensitivity NGS-based multiplexing (*51, 52*). Further details on quality control, sensitivity, specificity, and related metrics are available at https://www.olink.com.

### SARS-CoV-2 Serological Assays

Two serological assays were used as previously described (14). Briefly, the first assay, Elecsys® Anti-SARS-CoV-2 S, utilizes electrochemiluminescence to detect IgG, IgA, and IgM antibodies targeting the receptor binding domain (RBD) of SARS-CoV-2 spike (S) protein. Results are quantified from 0.4–250 U/mL, with values <0.8 U/mL regarded as negative and ≥0.8 U/mL as positive. The second assay, Elecsys® Anti-SARS-CoV-2, detects IgG and IgM antibodies against the nucleocapsid (N) protein via a recombinant N antigen. This qualitative test reports results as negative (cutoff index <1.0) or positive (cutoff index ≥1.0).

### SARS-CoV-2 Real-Time Quantitative PCR (RT-qPCR) Assay

SARS-CoV-2 nasal RNA (viral load) was quantified using a validated Abbott RealTime Quantitative SARS CoV-2 assay at the University of Washington Medicine Clinical Virology Laboratory, as previously described (14). Briefly, total SARS-CoV-2 RNA was extracted from nasopharyngeal or nasal swab specimens using the Roche MagnaPure LC automated platform. Detection of the SARS-CoV-2 RdRp and nucleocapsid (N) genes was performed on the Abbott m2000 System.

### Clinical Laboratory Assays

Routine clinical laboratory assays were conducted as part of the study protocol for the EPIC-HR (14) and EPIC-SR (28) trials (PPD Central Laboratory Services, Waltham, MA). Laboratory assessments included in this analysis comprised high-sensitivity C-reactive protein (hs-CRP), fibrinogen, albumin, monocytes, prothrombin time, prothrombin INR, erythrocytes, mean corpuscular hemoglobin concentration (MCHC), D-Dimer, glucose, haptoglobin, lactate dehydrogenase (LDH), creatine kinase, ferritin, lymphocyte to neutrophil ratio (LNR), lymphocytes, neutrophils, and procalcitonin.

### Signs and Symptoms Attributable to COVID-19

The presence and severity of COVID-19 signs or symptoms were self-collected by participants using an electronic diary daily through day 28, as part of the clinical study design as previously described (14,28). Signs and symptoms included cough, shortness of breath or difficulty breathing, fever (documented temperature >38°C [100.4°F]), or feeling feverish, chills or shivering, fatigue, muscle or body aches, diarrhea, nausea, vomiting, headache, sore throat, stuffy or runny nose, loss of smell, or loss of taste.

### Statistical Analysis

#### Data analysis and Visualization Tools

Statistical analyses of proteomics data were performed in R v4.4.1 with visualization using ggplot2 v3.5.1, ComplexHeatmap v2.20.0, and UpSetR v1.40.0.

#### COVID Signature Gene Set Scores

Sample-level COVID-19 signature scores were calculated using single sample Gene Set Enrichment Analysis (ssGSEA) implemented in the *ssGSEA2.0* package in R [PMID: 30563849] (61, 62). The Olink Explore 1536 proteomics platform (51,52) was used to measure COVID-19 signature gene set scores in plasma samples from EPIC participants.

Gene sets evaluated were from previously published proteomics and gene expression analyses published in Filbin et. al.(11) and Talla et. al. (12), along with the blood coagulation pathway from the MsigDb (49,50) gene ontology (55, 56) collection (Supplementary Table 2). To obtain sample-level normalized enrichment scores (NES), the ssGSEA function was run on centered and scaled NPX values (Olink assay output) using the following parameters: sample.norm.type = “rank”, weight=1, correl.type=“z.score”, statistic=“area.under.RES”, output.score.type=“NES”, min.overlap=3, global.fdr=T, nperm = 1000. To calculate sample-level change from baseline NES (CFB_NES), the ssGSEA function was applied to change from baseline NPX protein values (CFB_NPX) using the same parameters as described above.

### Statistical Models

Linear regression and linear-mixed models were independently fit for each protein, COVID-19 signature (ssGSEA) score, and laboratory value, with relevant contrasts extracted. To evaluate associations protein (NPX) and COVID signatures (ssGSEA) at baseline with serostatus and relevant disease severity risk factors at baseline, simple linear regression was performed using the *lm* function in R. To account for batch effects in data processing, a batch covariate was added into all NPX or ssGSEA analysis performed on the EPIC-HR dataset to adjust for batch effects in data processing, results in the models (NPX or ssGSEA) ∼ batch + Risk, where “Risk” was one of the following assessed at baseline and run separately: serostatus, hypertension, diabetes, Age >= 65 (binary), and BMI > 30 (binary). For EPIC-SR, all samples were processed in a single batch, and thus no batch effect was included. To test change from baseline of NPX protein values (CFB_NPX), COVID signature score (CFB_score) or lab value (CFB_lab) for associations with treatment effects, the following linear model was fit using the *gls* function (to model heterogenous variance by visit, with random subject effect) from the *nlme* package in R: “CFB∼ treatment + day + treatment*day”, where “CFB” was one of CFB_NPX, CFB_Score, or CFB_Lab, and an additional “batch” covariate was included for EPIC-HR only. Associations with incident adverse outcome were based on time to Hospitalization or death, and associations with incident symptom resolution were defined as “time to sustained symptom resolution”, defined to occur when all targeted COVID-19 symptoms are scored as absent for 4 consecutive days. There were 11 targeted symptoms: Muscle or Body Aches (ACHE), Shortness of Breath (BRTH), Chills (CHLS), Cough (CUGH), Diarrhea (DIAR), Feeling hot or feverish (FEVR), Headache (HEAD), Nausea (NAUS), Stuffy or Runny Nose (NOSE), Vomit (VOMT), and Sore Throat (THRT). Three additional symptoms were also analyzed here but not classified as “targeted” for symptom resolution – these were loss of sense of Smell (SMEL), loss of sense of Taste (TAST), and Low Energy or Tiredness (TIRD). For both of these incident endpoints, additional baseline covariates representing independent potential effects on these outcomes were adjusted for, specifically: Age, Sex, BMI, serostatus (+/-), Hypertension, Diabetes, Baseline Viral Load, and Severe *Targeted* Signs/Symptom at Baseline (binary). Cox regression models of time-varying analyte values, where analyte values from samples collected on or after the modeled event were censored, were fit using the *coxph* function in the *survival* package in R: “Surv(event, time) ∼ NPX + treatment + NPX*treatment + [covariates]”, with the same model being repeated replacing “NPX” with each of “SSGSEA Score” and “Lab value”. For protein associations with viral loads (VL), the following models were fit using the *lm* function: “Baseline_VL ∼ NPX + [baseline covariates, excluding viral load]” and “CFB_VL ∼ NPX + [baseline covariates, excluding viral load].” For proteins associated with symptoms at baseline, the following model was fit “Baseline_symptom ∼ NPX + [risk_factors].” P-values were adjusted for multiple hypothesis testing using the BH method. Again, for all models, a ‘batch’ covariate was added for EPIC-HR only, but not for EPIC-SR.

### Pathway Analysis and Visualization

Olink probes were mapped via UniprotIDs (from the annotation file provided by Olink) to the EntrezID of the corresponding genes using bioMart. One probe (OlinkID OID21327) measures both IL12A/IL12B and another probe (OlinkID OID20666) measures only IL12B. To limit redundancies, we remove OlinkID OID21327 from downstream analysis. Additional Olink IDs that were mapped to two different proteins were entered as two records of summary statistics when running pathway enrichment analysis. This pathway enrichment analysis was performed using the fast gene set enrichment analysis (fgsea) method implemented in the clusterProfiler (57) and ReactomePA (58) R packages using the following gene set collections: MsigDB hallmark v7.0 (52), WikiPathways (53), KEGG (59,60), Reactome (54), and Gene Ontology(49). Pathway enrichment was implemented separately for each contrast using the t-statistic (effect size divided by standard error), and input parameters were set at “minGSSize”=10,”maxGSSize” = 500, and “pvalueCutoff=1”, so that all proteins with summary statistics were considered. Relevant WikiPathways (53) pathways were visualized in Cytoscape v3.10.3 (64) using the *RCy3* (63) package in R.

### Immune Protein Classification

Proteins quantified by the Olink platform were assigned into immune system group using the Reactome database into “Adaptive Immune System” (id: R-HSA-12800218) or to the “Innate Immune System” (id: R-HSA-168249). Proteins that were assigned to both the innate and the adaptive immune system or that were not present in either group but present in the Immune System gene set (id: R-HSA-168256) or the gene ontology immune response gene set (GO:0006955) were assigned to the “General or Adaptive & Innate Immune System” group.

### Data Sharing Statement

The trial protocols and statistical analysis plans are available at: https://clinicaltrials.gov/ct2/show/NCT04960202 and https://clinicaltrials.gov/ct2/show/NCT05011513. Anonymized participant data will be made available upon reasonable request. Proposals will be reviewed and approved by Pfizer based on scientific merit. After approval of a proposal and signing of a data access agreement, data can be shared through a secure online platform. All data will be made available upon request from publication and extending for a minimum of 5 years from the end of the trial. See https://www.pfizer.com/science/clinical-trials/trial-data-and-results for more information.

